# A programmable TCR–CD3-based scaffold in natural killer cells enables highly cytotoxic and versatile targeting of intra- and extracellular antigens

**DOI:** 10.64898/2026.11.30.770353

**Authors:** Yuxin G. Chen, Yitong Chen, Robert L. Peters, James O. Townsend, Marie Verdonck, Alexander G. Colon-Vazquez, Andrea M. Vargas Morales, Raymond Quiñones-Alvarado, Uriel S. Bulow, Jialun Li, Jessica Duffy, Genna Mullen, Nicolas M. S. Galvez, Dimosthenis Sampatakos, Madison Leone, Alejandro B. Balazs, Eric P. Grewal, Angelique Hoelzemer, Abner Louissaint, Wilfredo F. Garcia-Beltran

## Abstract

Engineered natural killer (NK) cells are a promising platform for allogeneic cellular immunotherapy due to their innate cytotoxicity, favorable safety profile, and “off-the-shelf” potential. However, their ability to potently target diverse antigens remains limited. Here, we developed a TCR–CD3-based synthetic programmable antigen receptor complex (SPARC) that enables grafting of any TCR-derived (Vα/Vβ) or antibody-derived (VL/VH) antigen-binding domains into human NK cell lines. SPARC NK cells exhibited highly specific, sensitive, and potent cytotoxicity across diverse peptide–HLA and cell-surface antigens of viral, hematopoietic, and tumor origin. Transcriptional and metabolic profiling further revealed that SPARC signaling robustly induced genes associated with cytotoxicity, co-stimulation, and adhesion, while increasing cellular energy output and preserving metabolic flexibility. Notably, SPARC NK cells displayed faster killing kinetics than matched TCR-engineered T cells, with less pro-inflammatory cytokine production. When focusing on clinically relevant NK-92 cells, SPARC NK-92 cells showed superior tumor-cell killing compared to CAR NK-92 and CAR T cells under limited antigen availability and effector abundance. SPARC NK-92 cells also retained more cytotoxicity than CAR NK-92 cells following irradiation required for clinical use, with irradiated SPARC NK-92 cells significantly prolonging progression-free survival in a cervical carcinoma xenograft mouse model. Collectively, these findings establish SPARC as a modular scaffold that enables allogeneic NK cells to recognize intra- and extracellular antigens, allowing facile functional testing of TCR- and antibody-derived binders and supporting pre-clinical development of antigen-specific NK-cell therapies against cancer and other diseases.

## Introduction

Engineered antigen receptors have expanded the capacity of cytotoxic lymphocytes to recognize and eliminate malignant and other disease-associated cells, yet their therapeutic applications remain constrained by antigen accessibility, recognition sensitivity, receptor signaling, and cellular substrate. Chimeric antigen receptors (CARs), which couple antibody-derived antigen-binding domains to intracellular signaling domains, have emerged as the most widely adopted approach, achieving remarkable clinical efficacy against hematologic malignancies.^1,2^ However, conventional CARs are restricted to accessible cell-surface antigens, and their function can be limited by low target-antigen density.^2–6^ In contrast, T-cell receptors (TCRs) recognize peptides derived from intracellular proteins presented by human leukocyte antigen (HLA) and achieve signal amplification through the multichain CD3 complex, which underpins the exquisite sensitivity of TCRs for low-abundance peptide–HLA (pHLA) complexes.^2,7^ The complementary strengths and limitations of CARs and TCRs have motivated efforts to develop novel synthetic receptor platforms that combine diverse antigen targeting with sensitive recognition.

Recent studies have engineered T cells with such synthetic receptors, including synthetic TCR and antigen receptors (STARs) and HLA-independent TCRs (HITs), which couple TCR–CD3 signaling to antibody-derived recognition domains to target cell-surface antigens independently of HLA presentation with potent cytotoxicity.^8–10^ However, exogenous TCR expression in T cells is limited by mispairing with endogenous TCRs and competition for CD3 subunits, requiring engineering strategies that minimize interference.^8–10^ Additional limitations also include substantial inflammatory cytokine production and clinical toxicities (e.g., cytokine release syndrome [CRS], immune effector cell-associated neurotoxicity syndrome [ICANS])^11^, highlighting the need for alternative cellular platforms that more safely harness TCR–CD3 signaling.

Natural killer (NK) cells offer an attractive cellular substrate for exploiting TCR–CD3 signaling. As innate cytotoxic lymphocytes, NK cells lack endogenous TCR chains, eliminating the risk of mispairing between native and exogenous TCR chains while possessing intrinsic cytotoxicity against aberrant cells through missing-self recognition, stress-ligand sensing, and antibody-dependent cellular cytotoxicity.^12–19^ Moreover, NK cells offer potential for allogeneic, off-the-shelf therapy with favorable safety profiles, scalable manufacturing, and multiple sources, including peripheral blood, umbilical cord blood, hematopoietic stem cells (HSCs), induced pluripotent stem cells (iPSCs), and established NK cell lines, enabling broad clinical accessibility at reduced costs.^20–27^ The clinically tested NK-92 cell line is particularly well-suited for therapeutic engineering due to its ease of genetic modification, absence of donor-derived contaminating T cells, and capacity for continuous *ex vivo* expansion. However, while clinical safety has been demonstrated in trials using wild-type (WT) and CAR NK-92 cells, the pre-infusion irradiation required to prevent outgrowth in patients reduces their cytotoxicity and has been a key limitation to their efficacy.^28,29^

While NK-cell engineering has largely focused on introducing conventional CARs targeting cell-surface antigens, more recent studies have introduced TCR–CD3 complexes into NK cells to enable HLA-restricted antigen recognition and antigen-specific cytotoxicity.^30,31^ However, whether this multichain receptor complex can be engineered into a common receptor scaffold that accommodates diverse antigen-binding domains in human NK cells to target intra- and extracellular antigens with sensitive recognition, potent cytotoxicity, and limited inflammatory cytokine production remains to be explored. Here, we engineer the multichain TCR–CD3 signaling complex into a modular receptor scaffold, termed synthetic programmable antigen receptor complex (SPARC), in human NK cell lines to enable facile incorporation of any TCR- or antibody-derived antigen-binding domains. This endowed NK cells with sensitive and specific recognition of pHLA and cell-surface antigens coupled with potent cytotoxicity. We characterized transcriptional and metabolic responses in SPARC NK cells, and evaluated their cytotoxicity relative to matched T cells and CAR-based effectors across diverse tumor models, including an *in vivo* cervical carcinoma xenograft mouse model, demonstrating high tumor-killing activity with minimal pro-inflammatory cytokine production and toxicity. Collectively, these findings establish SPARC NK cells as a versatile engineered immune-cell platform that expands antigen recognition and harnesses TCR–CD3 signaling to unlock the cytotoxic potential of NK cells while retaining their favorable safety profile.

## Results

### Engineering the TCR–CD3 complex into a synthetic programmable antigen receptor complex (SPARC) enables modular antigen recognition by NK cells

Building on prior studies expressing canonical TCR–CD3 complexes in NK cells, we asked whether exogenous expression of CD3ζ, which is already endogenously expressed in NK cells,^32^ was fully dispensable for surface expression and pHLA binding. First, we introduced via lentiviral transduction a well-characterized public TCR recognizing the HLA-A*02:01-restricted influenza A M1_58-66_ epitope (FLU-TCR)^33^ along with CD3ε, CD3δ, and CD3γ adaptors into the human NK cell line KHYG-1, which expresses the CD8 co-receptor that facilitates HLA class I binding (**Fig. 1A**; **Fig. S1A**). To account for native TCR–CD3 stoichiometry, which contains two copies of CD3ε and one copy of CD3δ and CD3γ, we arranged the CD3 subunits in descending order of stoichiometric requirement within a 2A-linked polycistronic cassette (CD3εδγ), given the potential of reduced expression of downstream proteins.^34^ We found that co-expression of FLU-TCR and CD3εδγ was sufficient for surface CD3 expression and binding to influenza A M1_58-66_:HLA-A*02:01 tetramers (**Fig. 1A**). However, because endogenous CD3ζ is recruited by other activating receptors (e.g., NKp46, NKp30, CD16) in NK cells, we asked whether there is a limited cellular pool of CD3ζ that constrains TCR–CD3 assembly and whether additional exogenous CD3ζ would improve expression. To test this, we co-introduced CD3ζ either separately from CD3εδγ (CD3εδγ+ζ) or together in a stoichiometry-optimized polycistronic transgene cassette (CD3ζεδγ). Both configurations significantly increased surface CD3 expression and cognate pHLA tetramer binding compared with CD3εδγ alone, with CD3ζεδγ yielding the highest levels (**Fig. 1B**), indicating that exogenous CD3ζ maximizes TCR–CD3 reconstitution in NK cells.

**Figure 1:**
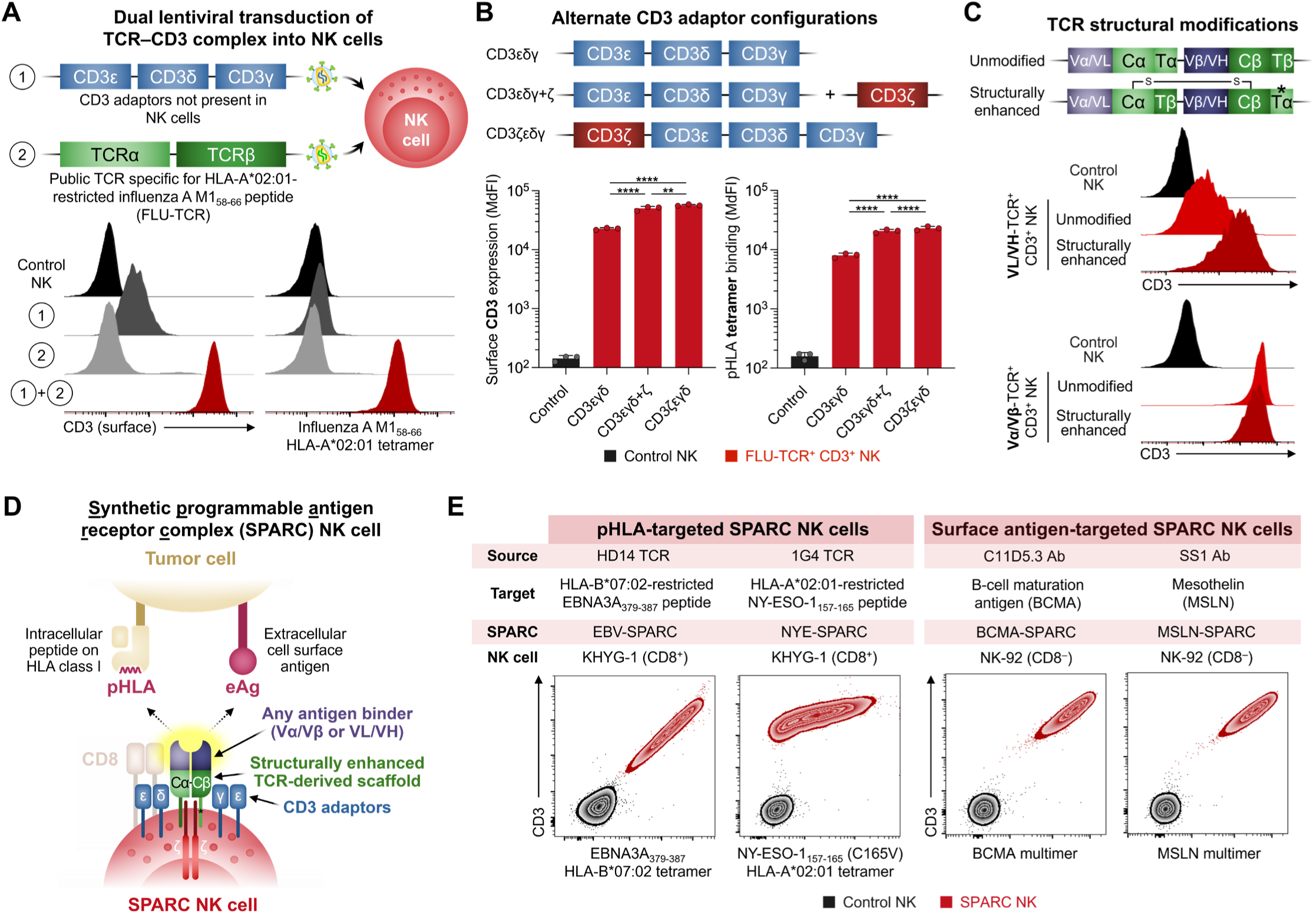
Engineering the TCR–CD3 complex into a programmable receptor platform in human NK cells to target intra- and extracellular antigens. (**A**) Schematic representations of dual lentiviral transduction of the TCR–CD3 complex into NK cells, with representative flow cytometry histograms showing surface CD3 expression and influenza A M1_58-66_ tetramer binding in cells transduced with CD3εδγ chains, influenza A M1_58-66_-specific TCRαβ (FLU-TCR) chains, or both. (**B**) Schematic representations of three CD3 adaptor configurations (CD3εδγ, CD3εδγ+ζ, CD3ζεδγ) and quantification of surface CD3 expression and cognate influenza A M1_58-66_ tetramer binding by flow cytometry, expressed as median fluorescence intensity (MdFI), in FLU-TCR^+^ KHYG-1 NK cells transduced with indicated CD3 adaptors (*n* = 3). Data are presented as mean ± s.d. Statistical significance was assessed by one-way ANOVA with Holm-Šídák multiple-comparisons test; only comparisons among CD3 adaptor configurations v1–v3 are shown. \*\**p* < 0.01, \*\*\*\**p* < 0.0001. (**C**) Schematic representations of unmodified and structurally enhanced TCR-derived receptor constructs, with representative flow cytometry histograms showing surface CD3 expression in KHYG-1 NK cells expressing the indicated VL/VH- or Vα/Vβ (FLU-TCR)-containing constructs together with CD3 adaptors. (**D**) Schematic illustration of the synthetic programmable antigen receptor complex (SPARC) platform for recognition of peptide–HLA complexes (pHLA) and extracellular cell surface antigen (eAg) by SPARC NK cells. (**E**) Summary of engineered SPARC NK cells, with representative flow cytometry plots showing surface CD3 expression and cognate tetramer binding in EBV-SPARC and NYE-SPARC KHYG-1 NK cells, or surface CD3 expression and cognate antigen-Fc multimer binding in BCMA-SPARC and MSLN-SPARC NK-92 cells. The NY-ESO-1_157-165_(C165V) heteroclitic peptide:HLA-A*02:01 tetramer was used for NYE-SPARC staining. Wild-type (untransduced) KHYG-1 or NK-92 cells were used as control NK cells where noted.

We next sought to engineer the TCR–CD3 complex into a modular receptor complex scaffold capable of accommodating both TCR-derived (Vα/Vβ) and antibody-derived (VL/VH) antigen-binding domains. However, initial grafting of VL/VH domains onto unmodified TCR constant domains resulted in only a modest and heterogenous increase in surface CD3 expression in transduced cells relative to control NK cells, in contrast to the pronounced increase observed with Vα/Vβ-grafted constructs (**Fig. 1C**). To improve expression, we introduced three structural modifications into the TCR constant domains: an engineered interchain disulfide bond,^35,36^ hydrophobic mutations in the TCRα transmembrane domain,^37^ and exchange of the membrane-proximal and transmembrane domains of TCRα and TCRβ (**Fig. 1C**).^38^ These modifications substantially increased surface CD3 expression in VL/VH-grafted constructs without altering the already high expression observed with Vα/Vβ-grafted constructs (**Fig. 1C**).

Together, optimization of the CD3 adaptor configuration and structural enhancement of TCR constant domains produced a highly expressed synthetic receptor in human NK cells, termed synthetic programmable antigen receptor complex (SPARC), with the potential to recognize either pHLA or cell-surface antigens (**Fig. 1D**). To evaluate the versatility of SPARC NK cells across diverse antigen specificities and recognition modalities, we generated a panel of receptor constructs targeting antigens expressed in hematopoietic and solid tumor cells. For pHLA targeting, we created two Vα/Vβ-grafted SPARCs, one targeting the HLA-B*07:02-restricted EBNA3A_379-387_ epitope derived from the viral oncoprotein EBNA3A expressed intracellularly in certain Epstein-Barr virus (EBV)-infected cells and EBV-associated malignancies^39,40^ (EBV-SPARC), and another targeting the well-characterized HLA-A*02:01-restricted NY-ESO-1_157-165_ epitope derived from the cancer-testis antigen NY-ESO-1 expressed intracellularly across multiple solid tumors (NYE-SPARC).^41,42,43^ For targeting of cell-surface antigens, we generated two VL/VH-grafted SPARCs recognizing B-cell maturation antigen (BCMA) and mesothelin (MSLN), termed BCMA-SPARC and MSLN-SPARC, respectively. BCMA is highly expressed on malignant plasma cells but also expressed at lower levels in subsets of normal B cells and B-cell lymphomas, whereas MSLN is a tumor-associated antigen frequently overexpressed in many solid tumors including those of gynecologic and gastrointestinal origins.^44–47^ Both pHLA-targeted SPARCs were lentivirally transduced into KHYG-1 NK cells (CD8^+^), whereas SPARCs targeting cell-surface antigens, which do not require CD8 co-engagement, were expressed in NK-92 cells (CD8⁻) given their established precedent in clinical studies.^27–29,48–50^ Remarkably, all SPARC NK cell lines exhibited robust surface CD3 expression and binding to their cognate pHLA tetramers or antigen multimers (**Fig. 1E**), highlighting the ability of SPARCs to accommodate distinct antigen-binding domains and enable recognition of both intracellularly derived and cell-surface antigens across different NK-cell backgrounds.

### SPARC couples specific and sensitive recognition of pHLA to potent NK-cell cytotoxicity

Having validated SPARC expression and antigen binding, we next examined the functionality of SPARC NK cells by directly assessing antigen-specific cytotoxicity and sensitivity. We first assessed EBV-SPARC NK-cell killing of a target cell line (T2) engineered to express HLA-B*07:02 and loaded with exogenously added peptides (**Fig. 2A**). Strikingly, EBV-SPARC NK cells demonstrated highly specific killing, with near-complete elimination (98.7% ± 0.1% killing) of T2 cells loaded with cognate EBNA3A_379-387_ peptide and negligible killing of irrelevant peptide-loaded target cells (7.3% ± 4.5% killing) (**Fig. 2B; Fig. S1B**). Downtitration of EBNA3A_379-387_ peptide further showed ongoing cytotoxicity of EBV-SPARC NK cells even at subnanomolar peptide concentrations where pHLA stabilization was virtually undetectable by surface staining (**Fig. 2C**), demonstrating highly sensitive antigen recognition. Time-lapse, live-cell imaging also revealed rapid killing kinetics (**Fig. 2D; Fig. S1C-D**) and potent cytotoxicity by EBV-SPARC NK cells across limiting effector-to-target (E:T) ratios (**Fig. S1E**). Quantification of EBV-SPARC NK-cell cytotoxicity using metrics previously established^15^ revealed a KR_50_ (E:T ratio that achieves 50% killing) of 0.40 and a KT_50_ (co-incubation time that achieves 50% killing) of 4.8 h (**Fig. S1F-G**). We then extended this analysis to NYE-SPARC NK cells, which also showed antigen-specific killing towards NY-ESO-1_157-165_ peptide-loaded T2 cells (HLA-A*02:01^+^), although with reduced potency and killing kinetics relative to EBV-SPARC NK cells (**Fig. 2E**; **Fig. S1E,H-J**). This difference in cytotoxicity was consistent with the reported affinities of the parental TCRs from which the Vα/Vβ domains were derived, since the EBNA3A_379–387_/HLA-B*07:02-specific HD14 TCR^39^ exhibits a higher affinity (1.2 µM) than the NY-ESO-1_157–165_/HLA-A*02:01-specific 1G4 TCR (32 µM).^51^ Altogether, these results demonstrated that Vα/Vβ-SPARCs couple specific and sensitive pHLA recognition to the cytotoxic effector program in NK cells to support potent targeting of intracellularly derived antigens.

**Figure 2:**
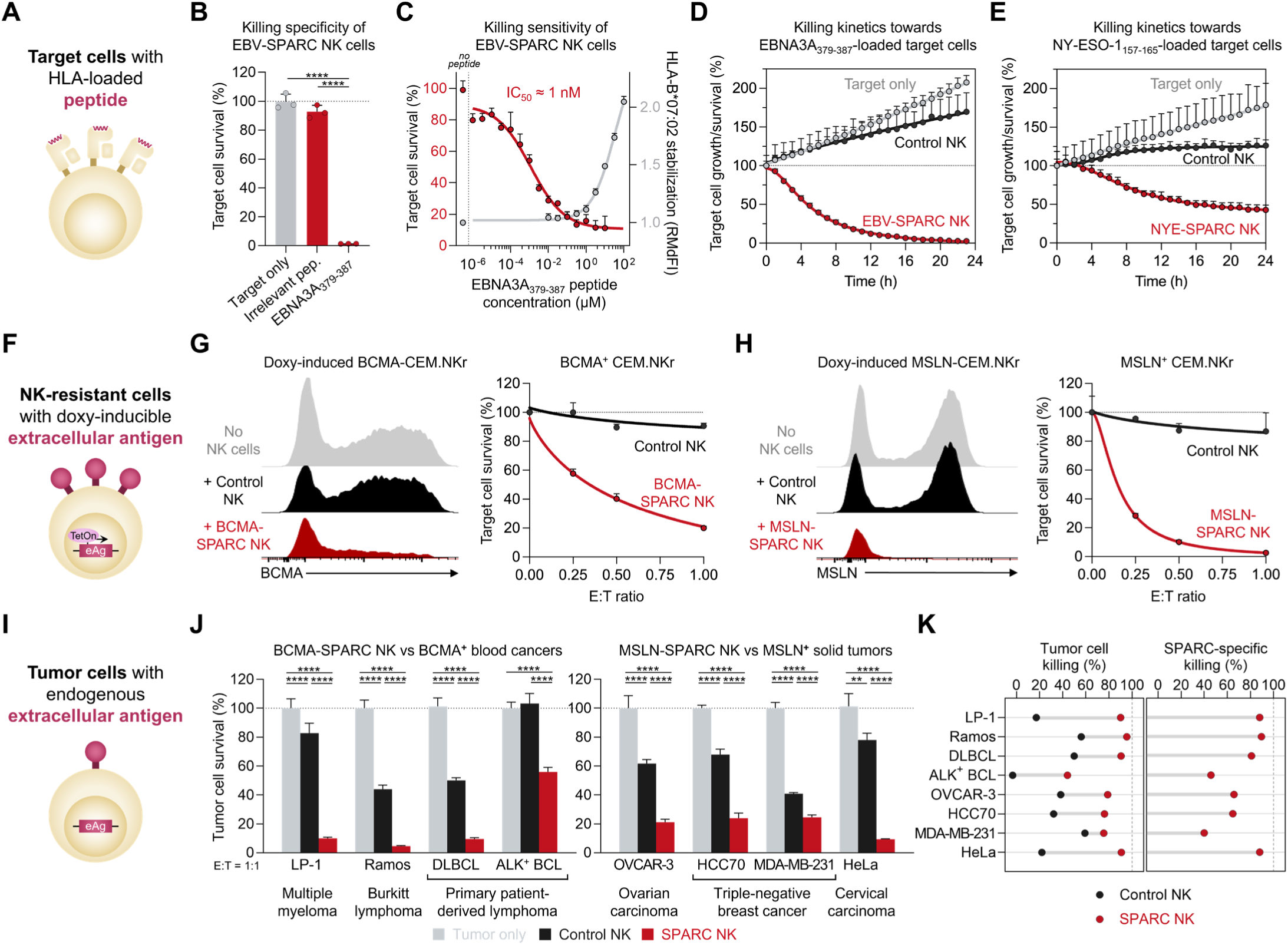
SPARC NK cells exhibit potent antigen-specific cytotoxicity across diverse hematopoietic and solid tumor antigens. (**A**) Schematic illustration of exogenous peptide loading onto HLA class I in T2 target cells. (**B–E**) Cytotoxicity of EBV-SPARC or NYE-SPARC KHYG-1 NK cells against peptide-loaded T2 cells expressing HLA-B*07:02 and HLA-A*02:01, measured by live-cell imaging. (**B**) Target cell survival following co-culture with EBV-SPARC NK cells against T2 cells loaded with cognate EBNA3A_379-387_ peptide or irrelevant influenza A M1_58-66_ peptide (E:T = 1:1; *t* = 18 h; *n* = 3). (**C**) HLA-B*07:02 stabilization (gray) and EBV-SPARC NK-cell cytotoxicity (red) across different EBNA3A_379-387_ peptide concentrations. Relative MdFI (RMdFI) was calculated by dividing MdFI at each peptide concentration by MdFI of stained T2 cells without peptide. Target cell survival was measured at 24 h (E:T = 0.5:1). Curves were fitted using four-parameter logistic (4PL) nonlinear regression, with IC_50_ from cytotoxicity curve indicated (*n* = 3). (**D**) Killing kinetics of EBV-SPARC NK cells against cognate peptide-loaded T2 cells at E:T = 1:1 (*n* = 3). (**E**) Killing kinetics of NYE-SPARC NK cells against cognate peptide-loaded T2 cells at E:T = 2:1 (*n* = 3). (**F**) Schematic illustration of doxycycline-inducible cell-surface antigen (eAg) expression in CEM.NKr cells. (**G, H**) Cytotoxicity of BCMA-SPARC (**G**) and MSLN-SPARC (**H**) NK-92 cells against CEM.NKr cells engineered to express doxycycline-inducible BCMA or MSLN (50 ng/mL doxycycline), respectively, at 24 h following co-culture. Representative flow histograms of surface antigen expression on CEM.NKr cells in E:T = 1:1 conditions at 24 h are shown (*n* = 3). Graphs measure survival of antigen^+^ CEM.NKr cells after 24 h co-culture with NK cells at the indicated E:T ratios (*n* = 3). (**I**) Schematic illustration of tumor cells endogenously expressing cell-surface target antigen. (**J**) Survival of indicated BCMA^+^ hematologic tumor cells and MSLN^+^ solid tumor cells following co-culture with the respective SPARC NK-92 cells, measured by flow cytometry at 6 h (BCMA, *n* = 6) or 18 h (MSLN, *n* = 3–6). (**K**) Average tumor cell killing (%) and SPARC-specific killing (%) of each target cell calculated from survival measurements in **J**. SPARC-specific killing was calculated as 100% – (% survival with SPARC NK/% survival with control NK). Data are presented as mean ± s.d. Control KHYG-1 or NK-92 cells expressed a matched fluorescent reporter. Target cell survival (%) was normalized to target-only wells at matched time points; target cell growth/survival (%) were calculated as percentage of live target cells relative to *t* = 0 h. Statistical significance was assessed by one-way ANOVA with Holm-Šídák multiple-comparisons test. \*\**p* < 0.01, \*\*\*\**p* < 0.0001. Abbreviations: DLBCL, diffuse large B-cell lymphoma; ALK^+^ BCL, anaplastic lymphoma kinase-positive B-cell lymphoma.

### Targeting of cell-surface antigens with VL/VH-SPARCs potentiates NK-cell cytotoxicity against hematopoietic and solid tumor cells

Having established the functional activity of Vα/Vβ-SPARCs in KHYG-1 NK cells, we next assessed the ability of VL/VH-SPARCs expressed in NK-92 cells to elicit antigen-specific killing of target cells expressing cognate cell-surface antigens. To isolate antigen-specific killing from natural cytotoxicity in NK-92 cells expressing BCMA-SPARC or MSLN-SPARC constructs, we introduced doxycycline-inducible BCMA or MSLN transgenes into NK cell-resistant CEM.NKr cells (**Fig. 2F**).^52^ Doxycycline induction resulted in heterogeneous surface expression of BCMA and MSLN, and upon co-incubation with SPARC NK cells, antigen-positive cells were potently and selectively eliminated while antigen-negative cells were preserved (**Fig. 2G-H**). We next examined whether SPARC NK cells could recognize tumor cells endogenously expressing these antigens (**Fig. 2I**). To this end, we assembled a panel of hematologic malignancies expressing BCMA, including a BCMA^high^ multiple myeloma cell line and a BCMA^low^ primary patient-derived ALK^+^ B-cell lymphoma, and solid tumor cells of breast and gynecologic origin expressing varying levels of MSLN (**Fig. S2A-D**). Both BCMA-SPARC and MSLN-SPARC NK cells mediated significant antigen-specific killing across all respective tumor models, including those with relatively low detectable antigen expression (**Fig. 2J-K; Fig. S2A-D**). Of note, susceptibility to SPARC NK-cell killing did not significantly correlate with susceptibility to natural NK-cell cytotoxicity (**Fig. S2E**). Collectively, these findings establish SPARC as a versatile platform that enables potent antigen-specific cytotoxicity against diverse pHLA and cell-surface antigens across distinct NK-cell backgrounds, extending the targeting capabilities of NK cells beyond their innate recognition pathways.

### SPARC signaling potently activates transcriptional pathways in NK cells similar to but distinct from TCR–CD3 signaling in T cells

To elucidate the cellular responses elicited by SPARC, we next examined the transcriptional expression of canonical TCR–CD3 signaling components in NK cells and the changes following SPARC engagement. Gene expression profiling of KHYG-1 NK cells, NK-92 cells, and peripheral blood-derived primary human NK cells revealed that despite lacking endogenous TCRs, NK cells express virtually all major components required for or associated with TCR–CD3 signaling in T cells (**Fig. S3A**), providing a molecular rationale for the potent functionality of SPARC NK cells when encountering antigen-positive targets. However, to characterize the transcriptional responses elicited by SPARC signaling independently of antigen-specific or target-cell interactions, we stimulated SPARC NK cells with an agonistic anti-CD3 antibody (OKT3),^53,54^ followed by bulk RNA-seq. For these studies, we selected EBV-SPARC NK cells given the structural similarities between Vα/Vβ-SPARCs and canonical TCR–CD3 complexes, minimizing potential differences in OKT3 engagement of CD3 and facilitating comparisons between OKT3-stimulated SPARC NK cells and T cells. OKT3 stimulation of SPARC NK cells significantly and markedly upregulated genes associated with cytotoxicity (*GZMB, FASLG*), chemotaxis (*CCL1*, *CCL3*, *CCL3L3, CCL4*, *CCL4L2*, *CCL20*, *CXCL8, XCL1, XCL2*), inflammation (*IFNG, TNF, CSF2*), cell adhesion and immune synapse formation (*ICAM1, CRTAM*), TCR stimulation (*EGR2, EGR4, NR4A2, NR4A3, IL2RA*), and co-stimulation (*TNFRSF4, TNFRSF9, TNFRSF18*) (**Fig. 3A**), with STRING analysis further supporting an interconnected cytokine-chemokine network enriched for inflammatory cytokine signaling and immune-cell recruitment (**Fig. S3B**). Transcriptional upregulation of adhesion and co-stimulatory molecules was of particular interest given their established roles in CAR effector-cell efficacy.^55–57^ Therefore, we performed flow cytometry and confirmed robust upregulation of surface ICAM-1, CRTAM, CD137 (4-1BB), and OX40 on SPARC NK cells following OKT3 stimulation (**Fig. S3C**), suggesting that SPARC signaling intrinsically induces molecular features associated with enhanced effector-cell functions that may reduce the need for additional SPARC engineering (e.g., additional co-stimulatory domains). Interestingly, when comparing these transcriptional responses to those elicited in OKT3-stimulated T cells (**Fig. S3D**), we found that 189 significantly upregulated genes were shared between SPARC NK cells and T cells, including *GZMB, IFNG, ICAM1, CRTAM, TNFRSF4*, and *TNFRSF9*, whereas 635 were unique to SPARC NK cells and 851 to T cells. Genes uniquely upregulated in SPARC NK cells included those associated with chemotaxis (*CCL2, CXCL8*), cytotoxicity (*FASLG*), and adhesion (*VCAM1, ITGA1, ITGA3, SLAMF1, SLAMF8*), whereas T cells uniquely upregulated other genes associated with inflammation (*IL4, IL5, IL9, IL21*), chemotaxis (*CXCL9, CXCL10, CXCL11, CXCL13*), exhaustion (*LAG3*), and regulatory function (*FOXP3*) (**Fig. 3B**). Hallmark gene set enrichment analysis (GSEA) further revealed enrichment of inflammatory and activation-associated pathways in stimulated SPARC NK cells, including TNFα–NFκB and IL2–STAT5 signaling, alongside negative enrichment of several metabolism-associated gene sets (**Fig. 3C**). Collectively, these findings demonstrate that SPARC signaling in NK cells induces a coordinated cytotoxic, inflammatory, co-stimulatory, and adhesion-associated transcriptional program that overlaps with, yet remains distinct from, TCR–CD3 signaling in T cells.

**Figure 3:**
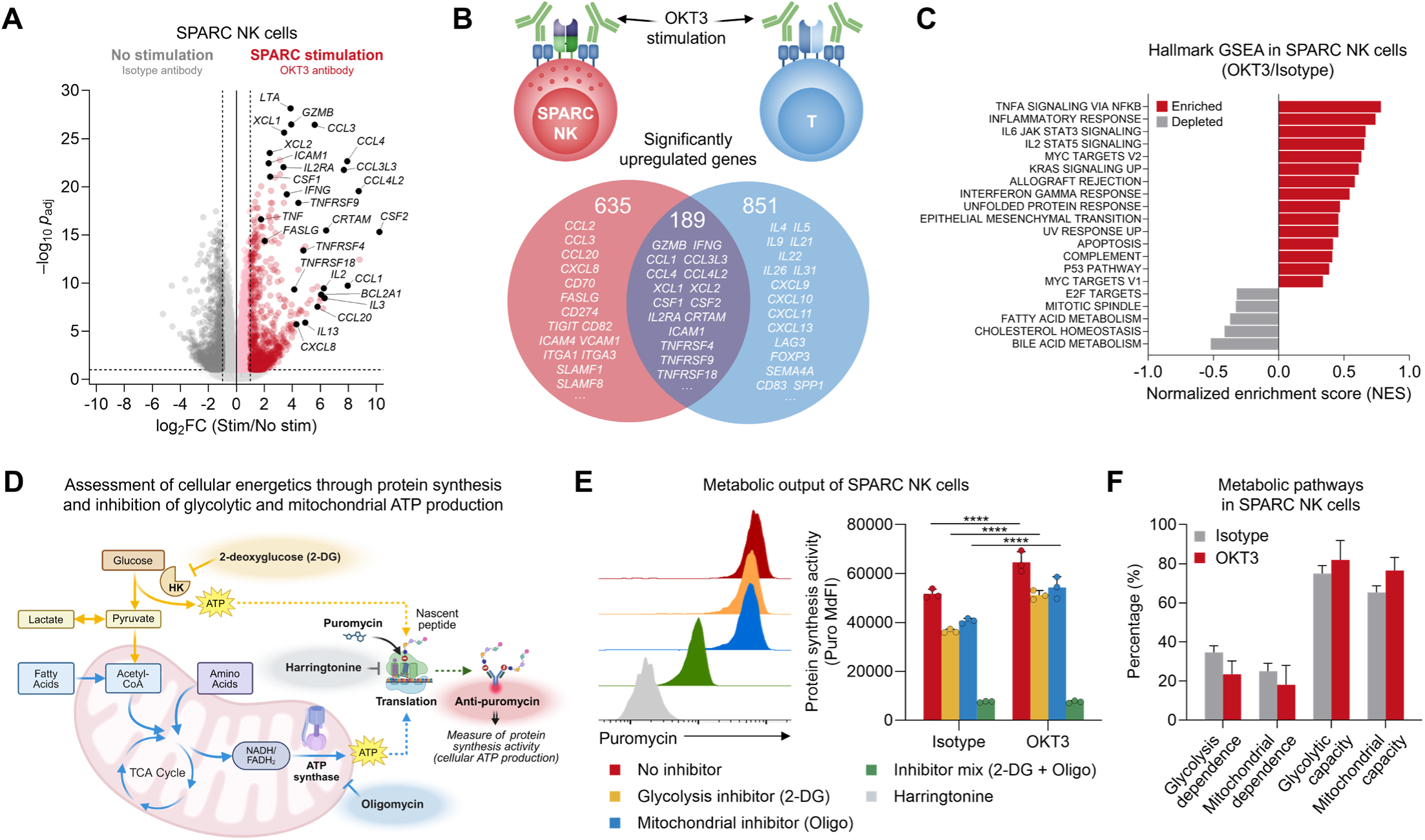
SPARC activation in NK cells drives robust transcriptional changes and increases metabolic output. (**A**) Volcano plot showing differential gene expression (DEG) in EBV-SPARC KHYG-1 NK cells following anti-CD3 (OKT3) stimulation, highlighting key genes significantly upregulated relative to no stimulation (isotype) controls (*n* = 3). (**B**) Schematic of anti-CD3 (OKT3) stimulation of EBV-SPARC NK cells and peripheral blood primary human T cells (top). Venn diagram showing genes uniquely upregulated in EBV-SPARC NK cells (635) or T cells (851), or upregulated in both (189), following OKT3 stimulation relative to isotype controls (bottom). Upregulated genes were defined using thresholds of log₂FC > 1 and –log_10_ *p_adj_* > 1. Selected genes from each category are indicated. (**C**) Gene set enrichment analysis (GSEA) of Hallmark pathways associated with EBV-SPARC NK cell activation following OKT3 stimulation. Enrichment scores are shown for substantially upregulated and downregulated pathways based on ranked gene expression changes. (**D**) Schematic overview of single-cell energetic metabolism by profiling translation inhibition (SCENITH) assay to assess glycolysis and mitochondrial oxidative phosphorylation (ox-phos) dependence on protein translation as a measurement of cellular energetics. (**E**) Protein synthesis activity of EBV-SPARC NK cells following OKT3 or isotype control stimulation, assessed by SCENITH assay using flow cytometric measurement of puromycin incorporation. Representative anti-puromycin staining histogram of each condition (left) and quantification of puromycin incorporation are shown (right; *n* = 3). (**F**) Glycolytic and mitochondrial dependency and capacity of EBV-SPARC NK cells, calculated from SCENITH measurements in **E**. Data are presented as mean ± s.d. Statistical significance in **E** and **F** was assessed using one-way Welch’s ANOVA with post hoc Tukey’s multiple-comparisons test. Only comparisons between isotype and OKT3 within matched inhibitor conditions (**E**) or individual metabolic parameters (**F**) are shown. Multiplicity-adjusted *p-*values are presented. \*\*\*\**p* < 0.0001.

### SPARC signaling increases cellular energy output while preserving metabolic flexibility

Given the observed transcriptional changes in metabolic pathways and the central role of metabolism in immune cell function, we further sought to assess cellular energetics in EBV-SPARC NK cells using the single-cell energetic metabolism by profiling translation inhibition (SCENITH) assay.^58^ SCENITH measures protein synthesis activity, which is among the largest ATP sinks in cells, as a surrogate for total cellular energy output by quantifying puromycin incorporation at a single-cell level. Metabolic dependencies and capacities are further determined by comparing protein synthesis activity at baseline versus after treatment with 2-deoxyglucose (a glycolysis inhibitor), oligomycin (a mitochondrial ATP synthase inhibitor), or both (**Fig. 3D**).^58^ Using this method, we discovered that OKT3 stimulation significantly increased protein synthesis in EBV-SPARC NK cells under both basal conditions and following treatment with 2-deoxyglucose or oligomycin, demonstrating a robust ability to compensate and meet increased cellular energy demand even under selective inhibition of either glycolysis or mitochondrial ATP production (**Fig. 3E**). As a result, glycolytic and mitochondrial dependencies and capacities remained comparable between unstimulated and stimulated cells (**Fig. 3F**). Taken together, these findings demonstrate that SPARC signaling in NK cells triggers an increase in cellular energetic output while maintaining metabolic flexibility, a feature that is desirable for metabolically hostile environments such as the tumor microenvironment.

### SPARC NK cells exhibit faster killing kinetics and less pro-inflammatory cytokine production than matched engineered T cells

To determine how the transcriptional overlap between SPARC signaling in NK cells and TCR–CD3 signaling in T cells extends to their functional responses, we compared cytotoxicity and inflammatory cytokine production between EBV-SPARC NK cells and matched engineered T cells. To directly compare antigen-matched responses across cell types, primary human T cells were engineered to express the structurally enhanced EBV EBNA3A_379-387_/HLA-B*07:02-specific TCR (EBV-eTCR) used for EBV-SPARC (**Fig. 4A**; **Fig. S4A**), which contains the exchanged membrane-proximal and transmembrane domains of TCRα and TCRβ that minimize mispairing with endogenous TCR.^59^ EBV-SPARC NK cells demonstrated more rapid elimination of target cells loaded with cognate EBNA3A_379-387_ peptide (KT_50_ of 4.3 h) than EBV-eTCR T cells (KT_50_ of 16.3 h) and exhibited higher killing potency (KR_50_ of 0.25 for SPARC NK versus KR_50_ of 0.77 for eTCR-T) as quantified by time-lapsed, live-cell imaging (**Fig. 4B; Fig. S4B**). Consistent with this superior cytotoxicity phenotype, intracellular staining also showed substantially higher granzyme B and perforin expression in NK cells than T cells at baseline (**Fig. 4C; Fig. S4A**). Despite their greater cytotoxic response, SPARC NK cells produced significantly lower amounts of pro-inflammatory cytokines than eTCR-T cells when killing target cells (**Fig. 4D-E**). These included IFN-γ, IL-6, and TNF-α, which are key inflammatory mediators implicated in CRS and ICANS associated with T-cell therapies.^60–62^ In contrast, SPARC NK cells secreted moderately higher levels of several chemokines, particularly CCR5 ligands CCL3, CCL4, and CCL5 (**Fig. 4D-E**; **Fig. S4C**). Altogether, these functional assays show that SPARC NK cells exhibit more potent cytotoxicity and limited pro-inflammatory cytokine secretion compared to matched engineered T cells, highlighting their potential for enhanced antitumor activity with reduced cytokine-mediated toxicity.

**Figure 4:**
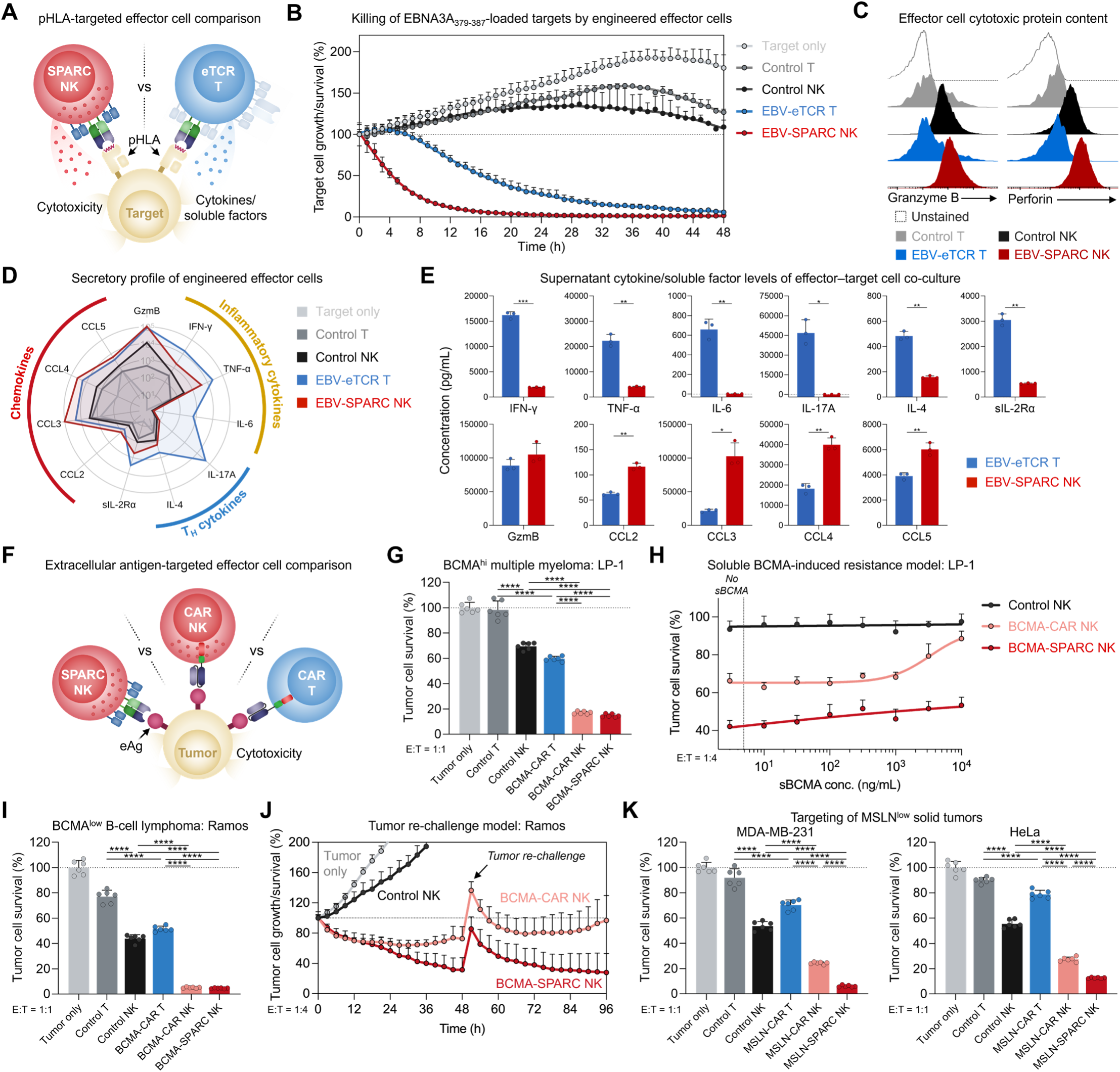
SPARC NK cells exhibit enhanced antigen-specific killing and less pro-inflammatory cytokine production than matched engineered T cells. (**A**) Schematic illustrations of pHLA-targeted SPARC NK cells and enhanced TCR (eTCR)-T cells killing against target cells with cognate pHLA complexes. (**B**) Killing kinetics of EBV-eTCR T cells and EBV-SPARC KHYG-1 cells against cognate EBNA3A_379-387_ peptide-loaded T2 cells, measured by live-cell imaging over 48 h (E:T = 1:1; *n* = 3). (**C**) Representative flow cytometry histograms showing intracellular granzyme B and perforin expression in CD8^+^ EBV-eTCR T cells and EBV-SPARC KHYG-1 cells, alongside corresponding control effector cells. (**D, E**) Secretory profiles of engineered effector cells following 48 h of co-culture with cognate peptide-pulsed T2 cells, assessed using a Luminex-based multiplexed ELISA with collected supernatants (*n* = 3). (**D**) Radar plot summarizing the mean concentrations (pg/mL) of 11 cytokines and soluble factors. (**E**) Individual cytokine or soluble factor concentrations (pg/mL) from co-culture with EBV-eTCR T cells and EBV-SPARC KHYG-1 cells. Statistical significance was assessed using multiple *t*-tests with correction for multiple comparisons across analytes and conditions. Adjusted *p-*values are denoted as * *p* < 0.05, ** *p* < 0.01, *** *p* < 0.001. (**F**) Schematic illustrations of SPARC NK cells, CAR NK cells, and CAR T cells targeting tumor cells expressing cognate extracellular antigen (eAg). (**G**) Survival of LP-1 cells following 6 h of co-culture with BCMA-targeted CAR T cells (ide-cel), CAR NK-92 cells, and SPARC NK-92 cells at E:T = 1:1, measured by flow cytometry (*n* = 6). CARs contain a membrane-proximal 4-1BB costimulatory domain and a CD3ζ stimulatory domain. (**H**) Survival of LP-1 cells following 6 h of co-culture with BCMA-targeted CAR and SPARC NK-92 cells at E:T = 1:4 in the presence of increasing concentrations of soluble BCMA (sBCMA; His-tagged), measured by flow cytometry (*n* = 3). (**I**) Survival of Ramos cells following 6 h of co-culture with BCMA-targeted CAR T cells (ide-cel), CAR NK-92 cells, and SPARC NK-92 cells at E:T = 1:1, measured by flow cytometry (*n* = 6). (**J**) Killing kinetics of BCMA-targeted CAR and SPARC NK-92 cells against Ramos cells over 96 h at E:T = 1:4, with Ramos re-challenge at 49 h, measured by live-cell imaging (*n* = 3). Data points exceeding 200% are not displayed. (**K**) Survival of MDA-MB-231 cells (left) and HeLa cells (right) following 18 h of co-culture with MSLN-targeted CAR T cells, CAR NK-92 cells, and SPARC NK-92 cells at E:T = 1:1, measured by flow cytometry (*n* = 6). Data are presented as mean ± s.d. Primary human T cells, KHYG-1 or NK-92 cells expressing a matched fluorescent reporter and an irrelevant transgene were used as controls. Endpoint target/tumor cell survival (%) was normalized to target/tumor-only wells at matched time points; longitudinal target/tumor cell growth and survival (%) over time were calculated as the fraction of live target/tumor cells at each time point relative to *t* = 0. Statistical significance in **G**, **I**, **K** was assessed by one-way ANOVA with Holm-Šídák multiple-comparisons test; only comparisons among eAg-targeted effectors, or between eAg-targeted effector cells and their corresponding controls, are shown. \*\*\*\**p* < 0.0001.

### SPARC NK cells demonstrate greater cytotoxicity than CAR effectors under limited antigen availability and effector abundance

Having benchmarked pHLA-targeted SPARC NK cells against matched eTCR-T cells, we next sought to benchmark cell-surface antigen-targeted SPARCs expressed in NK-92 cells against their conventional second-generation CAR counterparts (**Fig. 4F**). For this, a BCMA-CAR that shares the same antibody-derived VL/VH domains as BCMA-SPARC along with 4-1BB and CD3ζ signaling domains (biosimilar construct of FDA-approved idecabtagene vicleucel [ide-cel; Abecma]) was introduced into the same parental NK-92 cell line and primary human T cells. When tested against BCMA^+^ multiple myeloma cells (LP-1) at an E:T ratio of 1:1, both SPARC and CAR NK cells demonstrated significantly greater cytotoxicity than CAR T cells (**Fig. 4G**). However, since E:T ratios are often low *in vivo* and BCMA can be shed from multiple myeloma cells and act as a decoy receptor (a well-documented mechanism of clinical resistance to BCMA-directed therapies^63,64^), we challenged BCMA-SPARC and BCMA-CAR NK cells at a lower E:T ratio (1:4) in the presence of soluble BCMA (sBCMA). Remarkably, SPARC NK cells exhibited substantially greater killing than CAR NK cells at this low E:T ratio, and while CAR NK cells showed reduced activity at sBCMA concentrations exceeding 1 µg/mL, SPARC NK cells maintained robust target-cell killing across the tested sBCMA concentrations, spanning levels reported in the serum of multiple myeloma patients (**Fig. 4H**).^63,65^ The enhanced antitumor activity of BCMA-SPARC NK cells was also evident against BCMA^low^ B-cell lymphoma cells (Ramos) (**Fig. S2B**). Although both SPARC and CAR NK cells exhibited significantly greater cytotoxicity than CAR T cells (**Fig. 4I**), SPARC NK cells achieved greater and more sustained tumor control than their CAR NK counterparts under limiting E:T conditions and following tumor cell re-challenge (**Fig. 4J**). We next sought to extend our findings to MSLN-targeting effectors against solid tumor cells expressing variably low levels of surface MSLN. Therefore, MSLN-targeting effectors were tested against MSLN^low^ triple-negative breast cancer cells (MDA-MB-231) and MSLN^low^ cervical carcinoma cells (HeLa) (**Fig. S2D**). In both models, MSLN-SPARC NK cells showed significantly greater tumor-cell killing than matched CAR NK and CAR T cells (**Fig. 4K**). Interestingly, CAR T cells showed only modest cytotoxicity against these solid tumor cells at the tested E:T ratio despite exhibiting potent cytotoxicity at the same ratio against MSLN-expressing CEM.NKr cells (**Fig. S4D**).

Collectively, these findings demonstrate that SPARC NK cells outperform CAR NK and CAR T cells under conditions of low effector abundance and limited target-antigen availability, while capable of resisting soluble antigen-mediated inhibition of cytotoxicity, highlighting several potential advantages of SPARC NK cell therapy for targeting both hematologic malignancies and solid tumors.

### Cytotoxicity is well-preserved in SPARC NK-92 cells following irradiation required for clinical use

Given the enhanced antitumor activity of SPARC NK-92 cells relative to matched CAR NK-92 cells, we next sought to evaluate their suitability for clinical translation. Both wild-type and CAR NK-92 cells have been safely used in several human clinical trials to treat a variety of hematologic cancers and solid tumors.^27–29,48–50^ However, given their immortalized nature, their clinical use requires irradiation before administration to prevent outgrowth in recipients, which impairs their cytotoxicity and limits therapeutic efficacy. To establish the optimal irradiation requirements for SPARC NK-92 cells, we assessed their proliferation and outgrowth after irradiation with 1000, 750, 500, 250, and 0 cGy. Both 1000 and 750 cGy halted proliferation and prevented outgrowth of SPARC NK-92 cells, while 500 and 250 cGy exhibited eventual outgrowth in a radiation dose-dependent manner (**Fig. 5A**). Notably, upon assessing cytotoxicity against BCMA^low^ B-cell lymphoma cells (Ramos), we found preserved killing activity by BCMA-SPARC NK-92 cells at all doses except for 1000 cGy (**Fig. S5A**). To determine whether this resistance to irradiation-induced loss of cytotoxicity was specific to SPARC, we evaluated BCMA-CAR and control NK-92 cells following irradiation at equivalent doses, and discovered that both exhibited markedly greater dose-dependent reductions in cytotoxicity, consistent with previous studies (**Fig. S5A**).^66,67^ After identifying 750 cGy as the optimal dose that prevents outgrowth while maximizing cytotoxicity, we performed head-to-head comparisons with irradiated control, BCMA-CAR, and BCMA-SPARC NK-92 cells and found superior killing and tumor control by SPARC NK-92 cells (**Fig. 5B**). Extending these findings to MSLN-targeted NK-92 cells, we also demonstrated that irradiated SPARC NK-92 cells exhibited significantly more killing of MSLN^low^ cervical carcinoma cells (HeLa) than CAR NK-92 cells (**Fig. 5C**). Altogether, these results indicate that SPARC engineering confers an advantage over conventional CAR engineering in NK-92 cells by better preserving cytotoxicity following irradiation required for clinical use.

**Figure 5:**
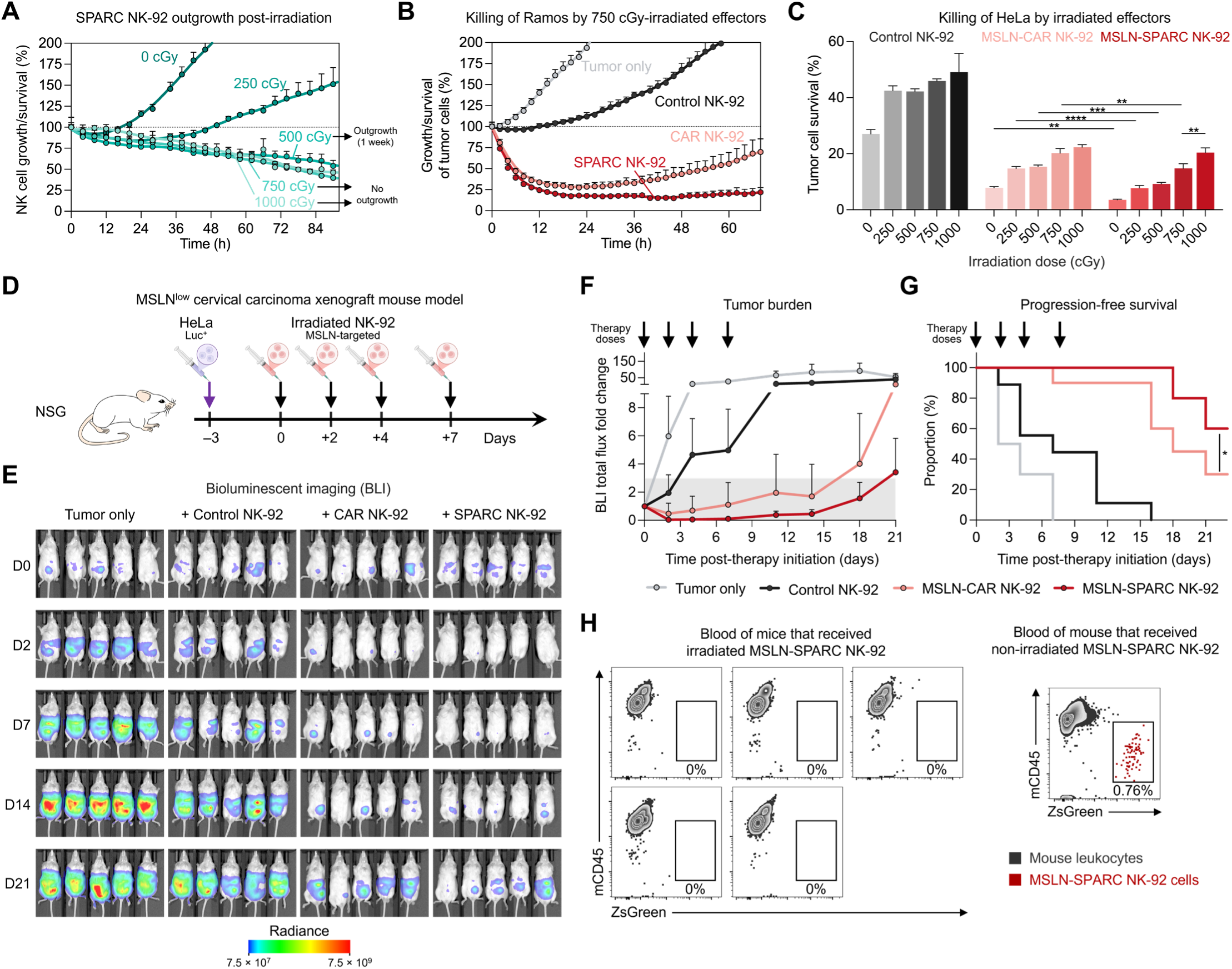
Irradiated SPARC NK-92 cells retain greater antitumor cytotoxicity and delay disease progression *in vivo* compared with CAR NK-92 cells. (**A**) Growth and survival of BCMA-SPARC NK-92 cells following irradiation at the indicated doses, measured by live-cell imaging over 92 h (*n* = 3) and then cultured for 3 more weeks to assess outgrowth. (**B**) Killing kinetics of 750 cGy-irradiated BCMA-targeting NK-92 cells against Ramos cells, measured by live-cell imaging over 68 h (E:T = 1:1; *n* = 3). Tumor cell growth and survival (%) over time were calculated as the fraction of live tumor cells at each time point relative to *t* = 0. Data points exceeding 200% are not displayed. (**C**) Survival of HeLa cells following 18-h co-culture with control, MSLN-CAR, or MSLN-SPARC NK-92 cells irradiated at the indicated doses, measured by flow cytometry (E:T = 1:1, *n* = 3). Statistical significance was assessed by two-way ANOVA with Tukey’s multiple-comparisons test; only relevant comparisons are shown: \*\**p* < 0.01, \*\*\**p* < 0.001, and \*\*\*\**p* < 0.0001. (**D**) Schematic of intraperitoneal (i.p.) HeLa xenograft model in NSG mice, with luciferase^+^ (Luc^+^) HeLa cells engrafted on day –3, followed by four i.p. administrations of 750 cGy-irradiated NK-92 effector cells (5 × 10^6^ cells per dose), or vehicle, on days 0, 2, 4, and 7. (**E**) Representative longitudinal bioluminescence imaging (BLI) of mice from baseline (day 0) to day 21 post-therapy initation. (**F**) Longitudinal HeLa tumor burden quantified as BLI total flux fold change relative to baseline (day 0) in the mice shown in **E**. The shaded region indicates ≤3-fold increase from baseline, corresponding to the predefined progression threshold. (**G**) Kaplan–Meier analysis of tumor progression-free survival following irradiated NK-cell treatments. Data were pooled from two independent experiments (tumor only and MSLN-CAR NK, *n* = 10 mice per group; control NK and MSLN-SPARC NK, *n* = 9 mice per group). Tumor progression was defined as the first BLI measurement exceeding 3-fold the baseline value. Mice remaining progression-free were right-censored at their last BLI assessment. Statistical significance between MSLN-CAR and MSLN-SPARC NK groups was assessed using the generalized Wilcoxon test: * *p* < 0.05. (**H**) Flow cytometry diagrams showing circulating MSLN-SPARC NK-92 cells (ZsGreen^+^mCD45^-^) in peripheral blood collected at the study endpoint (26 days) from mice treated with 750 cGy-irradiated (*n* = 5) and a separate mouse injected with non-irradiated MSLN-SPARC NK-92 cells for comparison. Percentages indicate the frequency of ZsGreen^+^mCD45^-^ cells among all viable cells. Data are presented as mean ± s.d. NK-92 cells expressing BCMA-SPARC, an irrelevant antigen specificity (BCMA), were used as controls in the HeLa (MSLN^+^) model. All NK-92 cells administered *in vivo* expressed membrane-bound IL-15. Growth and survival of cells (%) over time in **A** and **B** were calculated as the fraction of live cells at each time point relative to *t* = 0. Tumor cell survival (%) in **C** was normalized to tumor-only wells. BLI fold changes in **F** were normalized to individual pretreatment measurements at day 0.

### Irradiated SPARC NK-92 cells exhibit superior antitumor activity and delayed tumor progression relative to irradiated CAR NK cells *in vivo*

Having established the potent anti-tumor activity of irradiated SPARC NK-92 cells *in vitro*, we sought to validate their efficacy *in vivo* using an intraperitoneal cervical carcinoma xenograft model in NSG mice. For this, the MSLN^low^ cervical carcinoma cell line HeLa was modified to express luciferase and injected intraperitoneally into NSG mice. After confirming tumor engraftment with bioluminescent imaging, mice were treated with four doses of irradiated control, MSLN-CAR, or MSLN-SPARC NK-92 cells (**Fig. 5D**). Remarkably, both MSLN-targeted NK-92-cell therapies rapidly decreased tumor burden after the first dose, but only the MSLN-SPARC group maintained a low tumor burden during the course of NK-92 therapy injections, while the MSLN-CAR group exhibited tumor progression (**Fig. 5E-F**; **Fig. S5C**), similar to the kinetics of BCMA-SPARC and BCMA-CAR observed *in vitro* (**Fig. 5B**). In contrast, rapid tumor progression was observed for both tumor-only and control NK-92 groups (**Fig. 5E-F**; **Fig. S5C**). After completion of NK-92 therapy injections, tumor progression was delayed for both MSLN-CAR and MSLN-SPARC NK-92-treated mice, with MSLN-SPARC NK-92 therapy resulting in significantly greater progression-free survival than MSLN-CAR NK-92 (**Fig. 5G**). Of note, no significant weight changes were observed in any groups and no NK-92 cells were seen in circulation at the end of the study, highlighting no overt systemic toxicities or NK-92 cell outgrowth (**Fig. S5B; Fig. 5H**). Taken together, SPARC NK-92 cells retained antitumor cytotoxicity *in vivo* following irradiation and mediated sustained suppression of tumor growth more than CAR NK-92 cells, supporting further development of irradiated SPARC NK-92 cell therapies for future clinical studies.

## Discussion

In this study, we established SPARC as a modular TCR–CD3-based synthetic receptor platform in human NK cells that enables sensitive, specific, and potent cytotoxicity against diverse intra- and extracellular antigens. Previous studies have demonstrated that TCR-based synthetic receptors, including STARs and HITs, can enhance antigen recognition in engineered T cells,^8,9^ while reconstitution of TCR–CD3 complexes in NK cells has allowed targeting of tumor-associated pHLA antigens.^31^ Building on these advances, we integrated optimal CD3 adaptor configuration with a structurally enhanced TCR-derived scaffold that accommodates diverse antigen-binding domains to achieve robust targeting of pHLA and cell-surface antigens with highly potent NK-cell cytotoxicity under a unified platform.

The functional versatility of SPARC was shown across multiple viral, hematologic, and solid tumor antigens, demonstrating several functional advantages over conventional engineered cellular immunotherapies. Compared with matched engineered T cells, SPARC NK cells exhibited faster killing kinetics while producing lower levels of pro-inflammatory cytokines, including IFN-γ, IL-6, and TNF-α, demonstrating a favorable safety profile despite highly potent synthetic receptor signaling. Moreover, SPARC signaling induced a robust transcriptional response associated with cytotoxicity, adhesion, and co-stimulation while increasing cellular energy output even amidst inhibition of glycolytic and mitochondrial ATP production. Additionally, SPARC NK cells showed superior cytotoxicity compared with matched CAR T cells across multiple tumor models, and maintained greater antitumor activity than matched CAR NK cells under various conditions including low effector abundance, soluble antigen-mediated resistance, and tumor re-challenge. Importantly, we found SPARC offered additional benefits in irradiated NK-92 cell therapy by retaining greater cytotoxicity than matched CAR NK-92 cells following irradiation required for clinical use. This advantage resulted in enhanced tumor control and prolonged progression-free survival in a cervical carcinoma xenograft mouse model. Together, these findings extend the previously reported advantages of TCR-based synthetic receptors over conventional CARs in T cells to NK cells, while revealing additional functional benefits under therapeutically relevant challenges, including limited effector availability, soluble antigen-mediated resistance, metabolic constraints, and irradiation-induced functional impairment.

Importantly, the therapeutic potential of SPARC extends beyond oncologic applications. While both unmodified allogeneic NK cells and virus-specific T cells have been used to treat post-transplant viral reactivation,^68–71^ SPARC NK cells may combine the advantages of both approaches by integrating innate antiviral functions with potent antigen-specific cytotoxicity. Such a strategy could offer therapeutic benefits against viral infections, including herpesviruses (e.g., EBV, CMV), adenoviruses, polyomaviruses (e.g., JCPyV, BKPyV), hepatitis viruses (e.g., HBV), and human immunodeficiency virus. Furthermore, with growing evidence supporting the efficacy of CAR T-cell therapies in autoantibody-mediated autoimmune diseases,^72,73^ but also concerns regarding lethal systemic toxicities associated with T-cell activation,^74,75^ SPARC NK cells may offer a potentially safer alternative for targeting B-cell lineage antigens for depletion of autoreactive plasma cells or B-cell populations, providing a promising therapeutic strategy for the treatment of autoimmune disorders.

Several considerations warrant further investigation to advance the clinical translation of SPARC NK cells. First, while our functional characterization of SPARC was performed in human NK cell lines, including NK-92 cells with established clinical precedent,^28,48^ the expression of major TCR–CD3 signaling components in primary human NK cells provides a molecular rationale for extending SPARC engineering to primary human NK-cell populations and exploring their potential as longer-lived cellular therapies. Such efforts, however, will need to consider genetic engineering efficiency, expansion, persistence, donor variability, and NK-cell heterogeneity in activating and inhibitory receptor expression, which may influence signaling thresholds and effector functions.^76,77^ Second, additional *in vivo* studies across diverse tumor models and routes of administration will be important to characterize systemic trafficking, tumor infiltration, and the impact of immunosuppressive tumor microenvironments on therapeutic efficacy. Third, while SPARC expands NK-cell targeting capabilities to both pHLA and cell-surface antigens, its activity remains subject to the properties of the antigen-binding domain used. In particular, pHLA-targeted SPARCs remain restricted by HLA allele and peptide presentation, and differences in the affinity of antigen-binding domains may influence function, as suggested by the differences in tetramer binding and cytotoxicity observed between EBV-SPARC and NYE-SPARC NK cells. Finally, while NK cells intrinsically possess missing-self recognition (e.g., HLA class I downregulation) and stress-ligand sensing to eliminate diseased cells, as well as inhibitory receptor signaling to protect healthy cells from unintended damage, tumor antigen heterogeneity, antigen loss, and potential on-target, off-tumor effects of SPARC NK cells remain important considerations for clinical translation.

Ultimately, SPARC provides a versatile platform for the functional evaluation of TCR- and antibody-derived antigen-binding domains, directly linking antigen recognition to potent NK-cell cytotoxicity. More broadly, its integration of programmable antigen recognition and innate cytotoxic effector functions expands the possibilities for antigen-receptor discovery and the development of next-generation cellular immunotherapies across cancer, infectious diseases, and autoimmunity.

## Acknowledgements

The authors graciously thank Mary Carrington (Frederick National Laboratory) and members of the Hoelzemer laboratory, including Timo Trenkner, Tom Kraus, and Katharina Schiering (University Medical Center Hamburg-Eppendorf), for valuable scientific advice and insightful discussions. The authors also thank Malte Borggrewe (University Medical Center Hamburg-Eppendorf) and Dagny Reese (Stanford University) for guidance on RNA-sequencing data analysis, and Alison Ringel and Claire McIntyre (Ragon Institute of Mass General Brigham, MIT, and Harvard) for advice on metabolic profiling assays. We also thank Michael Waring, Kat Folz-Donahue, and Nathalie Bonheur of the Ragon Institute Flow Cytometry Core for expert technical support, and Caroline Warren and the staff of the Ragon Institute Vivarium for expert animal care and husbandry. W.F.G.-B. is supported by the Ragon Institute of Mass General, MIT and Harvard, the Department of Pathology at Massachusetts General Hospital, and the National Institutes of Health Director’s New Innovator Award (DP2CA311214). J.O.T. is supported by the Kinghorn Foundation as a Fulbright Future Postgraduate Scholarship Grantee. M.V. is supported by the Fayat Scholarship and the Belgian American Education Foundation (BAEF) Fellowship program. A.H. is supported by funding from the Federal Ministry of Research, Technology and Space (01KI2110) and the German Research Foundation (Deutsche Forschungsgemeinschaft [DFG], Collaborative Research Center [CRC]-1648/1 2024).

## Author Contributions

Y.G.C. and W.F.G.-B. conceptualized, designed, performed, and analyzed the experiments described, with scientific and design contributions from R.Q.-A., U.S.B., E.P.G., J.L., and A.H. Y.C., J.O.T., and M.V. performed a subset of experiments. R.L.P. conceptualized, designed, performed, and analyzed metabolism assays. A.G.C.-V. and A.M.V.M. performed mouse experiments with scientific input and technical help from J.D., G.M., N.M.S.G., D.S., A.B.B., and A.L. A.M.V.M. and Y.G.C. cloned DNA plasmid constructs. M.L. designed and tested membrane-bound cytokine constructs. Y.G.C. and W.F.G.-B. drafted the manuscript, with input from all authors.

## Competing Interests

W.F.G.-B., Y.G.C., R.Q.-A., U.S.B., and E.P.G. are inventors on a provisional patent application relating to the synthetic programmable antigen receptor complex (SPARC) platform described in this manuscript. The remaining authors declare no competing interests.

## Data and Code Availability

Data and reagents generated in this study are available from the corresponding author upon request. No custom code was generated in this study.

## Methods

### Cell lines and primary cells

#### Media formulations

Media are referred to throughout by the following designations. R10: Advanced RPMI-1640 (Thermo Fisher) supplemented with 10% fetal bovine serum (FBS; Avantor), 2 mM GlutaMAX (Life Technologies), and 100 μg/mL primocin (Invivogen). R10-50 and R10-500: R10 supplemented with 50 U/mL or 500 U/mL human IL-2 (R&D Systems), respectively. R20: R10 supplemented with additional FBS to achieve 20% FBS. D10: Advanced DMEM (Thermo Fisher) supplemented with 10% FBS, 2 mM GlutaMAX, and 100 μg/mL primocin. Primary NK-cell medium: R10 supplemented with 10% human serum (Sigma-Aldrich), 2 mM N-acetyl cysteine (Sigma-Aldrich), and 500 U/mL IL-2.

#### Cell lines and culture conditions

KHYG-1 (Accegen) and NK-92 (ATCC) were used as NK cell lines in this study. The identity of both cell lines was confirmed by morphology, bulk RNA-seq, and phenotyping analysis using flow cytometry. Both lines were cultured in R10-500. T2, CEM.NKr, Ramos, and HCC70 cell lines (ATCC) and the LP-1 cell line (DSMZ) were used as target cells and cultured in R10. MDA-MB-231 and HeLa cells (ATCC) were cultured in D10. The OVCAR-3 cell line was kindly provided by Dr. Christopher Ott (Massachusetts General Hospital) and was cultured in R20. EBV-transformed B lymphoblastoid cell line (BLCL) and patient-derived DLBCL and ALK^+^ BCL cells were used as in vitro models and were cultured in either R10 or maintained under culture conditions provided by Dr. Abner Louissaint’s laboratory (Massachusetts General Hospital). All cell lines were routinely tested for mycoplasma contamination using the MycoStrip 2.0 Mycoplasma detection kit (Invivogen) or Plasmidsaurus’ Mycoplasma detection screen (with bulk RNA-seq) and confirmed negative.

#### Human samples and ethics

Leukocyte-enriched whole blood was obtained from anonymous healthy blood donors from Mass General Brigham with approval from the Mass General Brigham Institutional Review Board (Protocol #2022P000699).

#### Primary human T cells

Primary human T cells were isolated from leukocyte-enriched whole blood donations using RosetteSep human T cell enrichment (StemCell Technologies) and density-gradient centrifugation using Histopaque-1077 (Sigma-Aldrich) as previously described.^12^ After isolation, cells were washed with PBS containing 2% FBS and cryopreserved in freezing medium consisting of 10% DMSO (Fisher Scientific) and 90% FBS at 1 × 10^7^ cells per mL per cryovial. For experiments, primary human T cells were thawed, seeded at 2 × 10^6^ cells/mL in R10-50, and rested overnight before experimental use.

#### Primary human NK cells

Primary human NK cells were similarly isolated from leukocyte-enriched whole blood using the RosetteSep Human NK-cell enrichment cocktail (StemCell Technologies) per manufacturer’s protocol. Isolated NK cells were washed and frozen down in aliquots of 5 × 10^6^ cells in 500 µL freezing medium. For assays, NK cells were thawed and cultured/expanded in primary NK-cell media in tilted flasks for 7–14 days before use.

### Vector design and constructs

#### Molecular cloning

DNA constructs were generated by gene synthesis (GenScript) and standard molecular cloning techniques. Plasmid backbones were digested with restriction enzymes (New England Biolabs), and inserts were obtained directly as gene fragments or amplified by PCR using corresponding oligonucleotide primers (IDT) and Q5 Hot Start High-Fidelity DNA Polymerase (New England Biolabs). Vector and insert fragments were purified from 0.8% agarose gels using the QIAquick Gel Extraction Kit (Qiagen) and assembled using the HiFi DNA Assembly Master Mix (New England Biolabs). DNA assembly products were then transformed into NEB Stable *E. coli* (New England Biolabs) and cultured on LB agar plates containing ampicillin (100 μg/mL) before selecting individual colonies for growth in Terrific Broth medium (Life Technologies) containing ampicillin (100 μg/mL). DNA plasmids were then purified from *E. coli* colony cultures using the QIAprep Spin Miniprep Kit (Qiagen). Plasmid sequences were then verified by plasmid sequencing performed by Plasmidsaurus using Oxford Nanopore Technology with custom analysis and annotation.

#### SPARC constructs

The synthetic programmable antigen receptor complex (SPARC) comprised two components: a CD3 adaptor construct and an antigen-specific T-cell receptor (TCR)-scaffold construct consisting of TCR-derived α/β constant domains with antigen-binding domains. CD3 adaptor constructs were encoded in a stoichiometry-optimized, 2A-linked polycistronic transgene cassette containing CD3ε, CD3δ, and CD3γ chains (CD3ɛδγ), with CD3ζ incorporated in the indicated configurations. All CD3 adaptor sequences were codon-optimized (GenScript) and cloned into lentiviral vectors containing an mTagBFP2 fluorescent marker. For the CD3εδγ+ζ adaptor, CD3ζ was encoded by a separate lentiviral vector containing a modified FusionRed fluorescent marker.^78^ For the antigen-specific TCR-scaffold construct, plasmids encoding unmodified and structurally enhanced TCR constant domains with antigen-binding domains targeting multiple pHLA complexes or surface antigens were used in this study. The enhanced construct comprised structural modifications of (i) introduction of an additional disulfide bond between the Cα and Cβ constant domains to stabilize the heterodimer, (ii) hydrophobic mutations within the α transmembrane domain to improve surface expression and receptor avidity, and (iii) exchange of the membrane-proximal and transmembrane domains between Cα and Cβ constant domains, such that the Cα is linked to the β membrane-proximal and transmembrane domains (Tβ), and vice versa.^35–38^ This construct alone, without the CD3 adaptor construct, was referred to as the enhanced TCR (eTCR) when expressed in primary human T cells. For pHLA antigen targeting, TCR variable domains specific for influenza A M1_58-66_ (clone ES556M1-16) and EBNA3A_379-387_-specific (clone HD14) were derived from published literature.^33,39^ The NY-ESO-1_157-165_-targeting TCR variable domains (clone 1G4) were derived from US Patent US008143376B2. For cell-surface antigen targeting, antibody-derived VL/VH domains targeting BCMA were obtained from the C11D5.3 scFv used in idecabtagene vicleucel (ide-cel; Abecma; US Patent US20210128619A1). The MSLN-targeting VL/VH domains were derived from the SS1 scFv in published literature.^79^ All sequences were codon-optimized (GenScript) and cloned into lentiviral vectors containing a ZsGreen fluorescent marker. Matched control vectors encoding an irrelevant transgene (ΔNGFR^1-277^) and ZsGreen were used as controls.

#### CAR constructs

Second-generation CAR constructs incorporating BCMA- and MSLN-targeting scFvs, derived from C11D5.3 and SS1 antibody clones, respectively, fused to 4-1BB and CD3ζ signaling domains were used. All sequences were codon-optimized (GenScript) and cloned into lentiviral vectors containing a ZsGreen fluorescent marker.

#### Target-cell constructs

T2 cells were transduced with a lentiviral vector containing HLA-B*07:02 and an emiRFP670 fluorescent marker for detection. CEM.NKr cells were transduced to express doxycycline-inducible BCMA or MSLN genes cloned into a pLVX-TetOne-Puro vector. pLVX-TetOne-Puro was a gift from Jason Sheltzer (Addgene plasmid #171123; http://n2t.net/addgene:171123; RRID:Addgene_171123).^80^ LP-1, Ramos, OVCAR-3, HCC70, MDA-MB-231, and HeLa were transduced to stably express emiRFP670 for fluorescence detection and, in the case of HeLa, firefly luciferase as well for bioluminescent imaging.

#### Lentivirus production

Lentiviruses were produced as previously described.^13^ HEK293T cells (ATCC) were transfected with the VSV-G envelope vector (pMD2.G; NIH AIDS Reagent Program), HIV-1 gag-pol packaging vector (psPAX2; NIH AIDS Reagent Program), and the transgene vector of interest at a mass ratio of 1:2:3 using Lipofectamine 3000 (Life Technologies). VSV-G-pseudotyped lentivirus supernatants were collected 48 h after transfection and concentrated by precipitating in PEG-8000 (RPI).

### Generation of engineered cells

#### Lentiviral transduction of NK cell lines

KHYG-1 and NK-92 cells were seeded at 1 × 10^5^ cells per well in 96-well plates in R10-500 with 5 µM BX795 (MedChemExpress) and 5 µM MRT67307 (MedChemExpress). Following 30 min of incubation, concentrated lentiviruses were added at a 1:5 volume ratio to the culture medium with 100 µg/mL poloxamer synperonic F108 (Sigma-Aldrich), followed by spinfection (1000 × *g,* 1 h, 37°C). Cells were then incubated for 3 h at 37°C/5% CO_2_ before fresh media exchange.

#### Lentiviral transduction of primary human T cells

Primary human T cells isolated from whole blood were thawed and seeded at 1 × 10^6^ cells per well in 24-well plates in R10-50. Cells were then stimulated with CD3/28 Dynabeads (Life Technologies) at a 0.3:1 bead-to-cell ratio overnight (16–18 h) and subsequently transduced with concentrated lentivirus (1:5 volume ratio to the culture medium). Transduced T cells were assessed for transgene expression at 72 h post-transduction and expanded for 7–10 days, followed by CD3/28 Dynabead removal and overnight rest prior to experimental use.

#### Lentiviral transduction of target cells

Target or tumor cell lines were seeded at 1 × 10^5^ cells per well in 96-well plates with their respective culture media. Concentrated lentiviruses were added at a 1:5 volume ratio to the culture medium with 100 µg/mL poloxamer synperonic F108, followed by spinfection (1000 × *g,* 1 h, 37°C). Cells were then incubated at 37°C/5% CO_2_ and culture medium was added or exchanged 24–48 h post-transduction.

#### Fluorescence-activated cell sorting

Transduced cells were collected 72 h post-transduction and fluorescence-activated cell sorting was performed using the SH800 cell sorter (Sony). Sorted cells were expanded and verified for fluorescent reporter expression before using for downstream experiments.

### Cell treatments and stimulations

#### Peptide stabilization assay

T2 cells were collected and resuspended to a concentration of 1 × 10^6^ cells/mL in R10 and seeded at 1 × 10^5^ cells per well in round-bottom 96-well plates. Peptides were added to corresponding wells using half-log (10^1/2^)-fold serial dilutions, starting at 100 μg/mL. Cells were incubated at 26°C/5% CO_2_ for 12–16 h, after which surface HLA expression was assessed by flow cytometry.

#### Peptide loading

T2 cells were incubated with peptide-containing medium (10 μg/mL) at 26°C/5% CO_2_ for 1–2 h prior to co-culture with effector cells. For peptide titration cytotoxicity assays, T2 cells (2.5 × 10^4^ cells in 100 μL per well) were incubated with half-log (10^0.5^)-fold serial dilutions of peptide-containing medium, starting at 10 μg/mL, in 96-well plates, followed by incubation at 26°C/5% CO_2_ for 1–2 h and transfer of cells to corresponding assay wells for co-culture with effector cells.

#### OKT3 stimulation

SPARC KHYG-1 or primary human T cells were seeded at 5 × 10^5^ cells per well in round-bottom 96-well plates in their respective culture media. Cells were stimulated with 100 ng/mL of anti-human CD3 antibody (clone OKT3; BioLegend) or IgG1/κ isotype control antibody (BioLegend) and incubated at 37°C/5% CO_2_ overnight (16 h) prior to washing and downstream assays.

#### Doxycycline treatment

Doxycycline was thawed and added to culture medium at a final concentration of 50 ng/mL. TetOne-transduced CEM.NKr cells were resuspended at 5 × 10^5^ cells/mL in doxycycline-containing medium and incubated overnight (16–18 h) in the dark prior to use for downstream assays.

#### Soluble BCMA treatment

Recombinant His-tagged BCMA protein (Sino Biological), referred to as soluble BCMA (sBCMA), was reconstituted in PBS at 250 μg/mL and subsequently diluted in culture medium. Half-log (10^0.5^)-fold serial dilutions of sBCMA-containing medium were prepared in 96-well plates, followed by addition of LP-1 target cells and corresponding effector cells, with a maximum final sBCMA concentration of 10,000 ng/mL during co-culture.

#### Cell irradiation

Cells were resuspended in culture medium at the desired density and irradiated using an X-RAD irradiator (Precision X-Ray) at the indicated doses (250–1000 cGy) immediately prior to use in downstream assays and experiments.

### Cytotoxicity assays

Target cells (2.5 × 10^4^ cells in 100 μL per well) were co-cultured with corresponding effector cells (100 μL per well) at the indicated effector-to-target (E:T) ratios, as previously described.^15^ Target cells lacking fluorescent markers were labeled with CellTrace eFluor670 (Life Technologies) at a final concentration of 0.25 μM prior to co-culture. Adherent target cells were seeded 16–18 h before effector-cell addition at densities determined from their growth kinetics to achieve approximately 2.5 × 10^4^ target cells per well at the start of co-culture. Following effector cell addition and soft spin (100 × *g*, 2 min), plates were either transferred to the IncuCyte SX5 live-cell imaging instrument (Sartorius) for longitudinal imaging acquisition or incubated at 37°C/5% CO_2_ for the indicated duration before endpoint flow cytometry readout. Target cell growth and survival (%) were calculated relative to the initial viable target-cell count at *t* = 0 for longitudinal killing kinetics, whereas target cell survival (%) was normalized to target-only controls at the corresponding time point.

### Microscopy

#### Real-time, live-cell imaging

Setup, image acquisition, and analysis were performed using the IncuCyte SX5 live-cell imaging instrument (Sartorius) as previously described.^15^ All imaging assay media contained SYTOX Orange (Thermo Fisher) at a final concentration of 0.1 μM. Three images per well were acquired at each indicated time point. Non-adherent Cell-by-Cell analysis and classification were performed using the IncuCyte 2021C software to quantify raw live emiRFP670-expressing target cells (NIR^+^/Orange^-^) and NK cells (Green^+^/Orange^-^) over time. For re-challenge assays, at the indicated time points, 100 μL of supernatant was carefully removed from each well and replaced with 100 μL of fresh medium containing either target or effector cells at the desired density. Soft spin (100 × *g*, 2 min) was performed prior to continuing imaging.

#### Quantification of cytotoxicity contour plots

Target cell growth and survival were represented as a function of the initial E:T ratio (*E*) and co-culture duration (*t*), denoted S(*E,t*), and normalized to 100% at baseline, such that S(*E*,0) = 100%. The 50% survival isocline (*C_50_*) was defined as the set of E:T ratios and time points at which target cell survival equals to 50% of baseline:

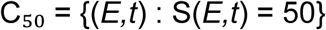

Three quantitative parameters were derived from the C_50_ isocline, where *E_max_* represents the maximum E:T ratio and *t_max_* represents the total assay duration:

- KR_50_ (killer-to-target ratio for 50% killing): the lowest initial E:T ratio at which target cell survival falls to 50% at half of the total assay duration (*t\** = *t_max_*/2).
- KT_50_ (killer co-incubation time for 50% killing): the earliest co-culture time at which target cell survival falls to 50% at an E:T ratio of 1 (*E* = 1).
- IKI_50_ (integrated killing index): the fraction of the (*E,t*) plane in which target cell survival is below 50%, calculated as IKI_50_ = [1/(*E_max_* × *t_max_*)] ∬ 𝟙[S(*E*,*t*) < 50] dt dE, where 𝟙 denotes the indicator function (equal to 1 when the condition is satisfied, 0 otherwise). IKI_50_ ranges from 0 (50% survival never reached) to 1 (survival below 50% throughout the plane).

KR_50_ and KT_50_ correspond to the intersections of C_50_ with the line *t* = *t\** and the line *E* = 1, respectively, and were calculated by linear interpolation between adjacent measurements. Where survival did not reach 50%, KR_50_ and KT_50_ were reported as >*E_max_* and >*t_max_*, respectively. Where the 50% intersection occurred below the lowest tested E:T ratio, KR_50_ was reported as <*E_min_*.

### Flow cytometry

#### Surface antibody staining

Cells were washed with flow buffer consisting of PBS with 2% FBS and 2 mM EDTA (Thermo Fisher) and stained with fluorophore-conjugated antibodies of interest (1:10–1:50 dilution) for 15 min at 4 °C. Cells were then washed and resuspended in the flow buffer containing 5 μg/mL DAPI (BioLegend) as a viability dye.

#### Intracellular staining

Cells were first stained with surface antibodies and Live/Dead Fixable Blue (Thermo Fisher) for 15 min at 4°C. Cells were then fixed and permeabilized using BD Cytofix/Cytoperm and BD Perm/Wash (BD Biosciences), followed by intracellular staining with fluorophore-conjugated antibodies of interest for 15 min at room temperature. Cells were washed and resuspended in the flow buffer prior to readout.

#### HLA tetramer preparation and staining

Biotinylated HLA monomers of EBNA3A_379-387_ `RPPIFIRRL`/HLA-B*07:02 (Fred Hutch Cancer Research Center), influenza A M1_58-66_ `GILGFVFTL`/HLA-A*02:01 (Fred Hutch Cancer Research Center), and heteroclitic NY-ESO-1_157-165_(C165V) `SLLMWITQV`/HLA-A*02:01 (NIH Tetramer Core Facility) were conjugated with streptavidin-APC (BioLegend) at room temperature to generate fluorescent HLA tetramers. Cells were then stained with a final HLA tetramer concentration of 40 nM in 2% FBS in PBS for 30 min at 4°C, and stained with appropriate antibodies before flow cytometric analysis.

#### Fc–protein multimer preparation and staining

Fc-tagged BCMA or MSLN proteins (Sino Biological) were reconstituted in PBS at 250 μg/mL and mixed with Alexa Fluor 647-conjugated protein A at a 2:1 molar ratio to generate fluorescent Fc protein:protein A multimers. The multimers were then used for staining at a final Fc protein concentration of 10–20 μg/mL.

#### Acquisition and analysis

Flow cytometric readouts were acquired using BD FACSymphony A5 or Cytek Aurora flow cytometer. Doublets were excluded using forward and side scatter gating, and dead cells were excluded using viability dyes. Fluorescence compensation or spectral unmixing was performed when applicable. All data analyses were performed using FlowJo v10 (BD Biosciences).

#### Antibodies and staining reagents

Streptavidin-APC, HLA-A2-PE, FLAG (DYKDDDDK)-APC, CD3-PerCP-Cy5.5, CD3-PE, CD3-BV605, CD8α-Pacific Blue, CD4-BV785, Perforin-PE-Cy7, GZMB-AF700, BCMA-PE, 4-1BB (CD137)-APC, OX40 (CD134)-PE, CRTAM (CD355)-PE, ICAM-1 (CD54)-PE, Puromycin-AF647, mouse CD45 (mCD45)-PE, human CD45 (hCD45)-AF700 (all from BioLegend), and Mesothelin-PE (R&D Systems).

### Metabolic profiling by SCENITH

OKT3-stimulated or isotype control-treated NK cells were washed and resuspended in R10-500 containing metabolic inhibitor mixes: 2-deoxyglucose (2-DG; 100 mM), oligomycin (1 μM), or both, as previously described in the literature.^58^ Harringtonine (3.75 μM) was included as a negative control. Cells were incubated at 37°C for 30 min, after which puromycin was added to all wells at a final concentration of 10 μg/mL and incubated for an additional 40 min at 37°C/5% CO_2_. Cells then proceeded to surface and intracellular staining prior to flow cytometry. Anti-puromycin MdFI across conditions was analyzed using one-way Welch’s ANOVA with post hoc Tukey’s multiple-comparisons test. Multiplicity-adjusted *p* values were presented. Glycolytic dependence, mitochondrial dependence, glycolytic capacity, and mitochondrial capacity were calculated as follows:

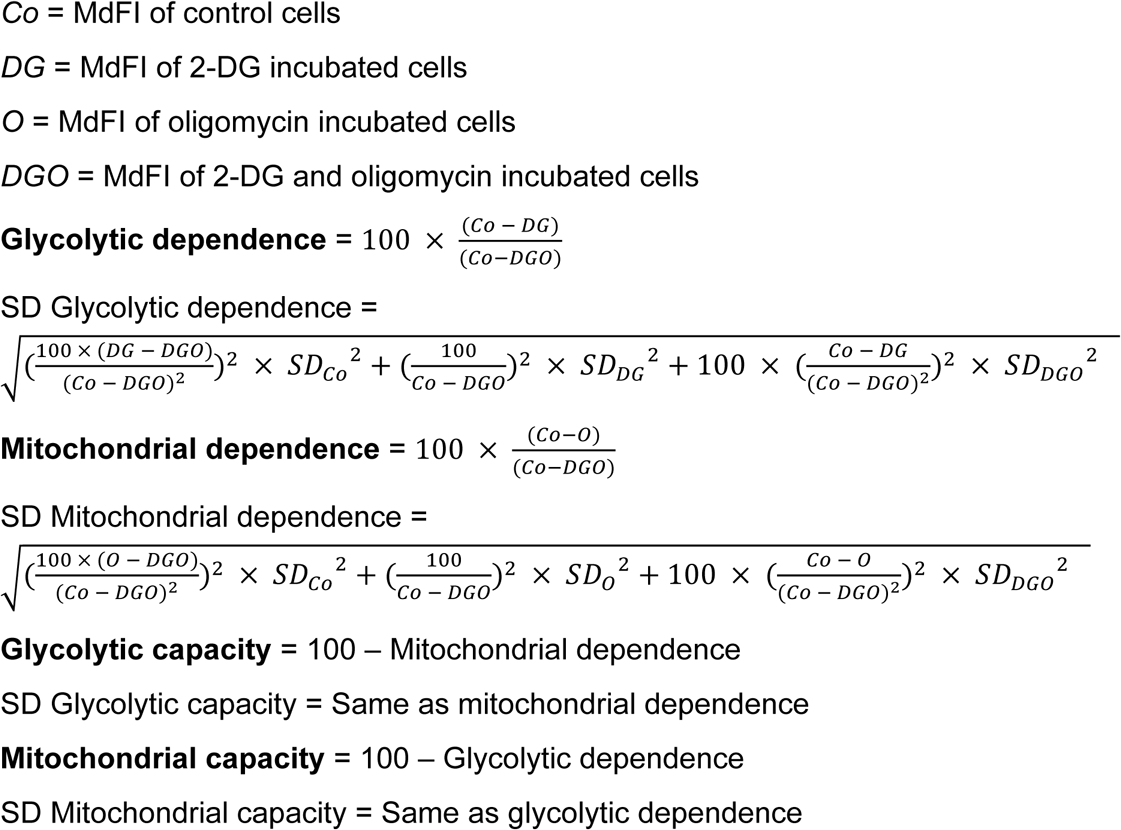

### Cytokine quantification by multiplexed ELISA

At the end of cytotoxicity assays, supernatants were collected from all wells into round-bottom 96-well plates and stored at –80°C until analysis. Supernatants were thawed and diluted 1:1 with calibrator diluent, then processed using the Human XL Cytokine Discovery Premixed Kit (R&D Systems) according to the manufacturer’s instructions. Analyte measurements were acquired using a FlexMap 3D instrument. Standard curves for each analyte were generated using a four-parameter logistic (4PL) nonlinear regression and analyte concentrations were calculated from the corresponding standard curves.

### Transcriptomic analysis

#### RNA extraction and bulk RNA-sequencing

Approximately 3 × 10^5^ cells per sample were collected and washed with PBS. Cell pellets of each sample were thoroughly resuspended in 50 μL of DNA/RNA Shield (Zymo Research) and vortexed at maximum speed for 30 s before submitting to Plasmidsaurus for library preparation and Illumina sequencing (3’-end RNA sequencing, 10-15 million reads per sample). Gene mapping and hit count data were analyzed in iDEP 2.50 (https://bioinformatics.sdstate.edu/idep/) to calculate CPM using edgeR and perform differential gene expression analysis using limma-voom (significance set at log_2_FC >1 and –log_10_ *p_adj_* >1). Gene set enrichment analysis (GSEA) was conducted using the Hallmark database (FDR cutoff 0.1).

#### Protein–protein association network analysis

24 selected differentially expressed genes (DEGs) identified between isotype control- and OKT3-stimulated SPARC-NK cells were analyzed using the STRING database (version 12.5; https://string-db.org/), with *Homo sapiens* selected as the reference organism. Protein association networks were constructed using a minimum required interaction confidence score of 0.500, excluding text-mining evidence and without additional interactors. Network clustering was performed using Leiden clustering with a resolution parameter of 0.5. Functional enrichment analysis was performed using Gene Ontology and Reactome pathway annotations, with false discovery rate (FDR)-adjusted *P* values reported as provided by STRING.

### In vivo studies

#### Cervical carcinoma xenograft mouse model

All animal studies were performed at the Ragon Institute of Mass General Brigham, MIT, and Harvard in accordance with institutional guidelines and protocols approved by the Institutional Animal Care and Use Committee (protocol number 2024N000050). Six-week-old female NOD.Cg-Prkdc^scid^ Il2rg^tm1Wjl^/SzJ (NSG) mice were obtained from Jackson Laboratory and maintained under standard housing conditions. Mice were engrafted intraperitoneally (i.p.) with 2.5 × 10^5^ HeLa cells stably expressing firefly luciferase and emiRFP670 on day –3.

#### In vivo NK-cell treatment

NK-92 cells expressing BCMA-SPARC (irrelevant antigen specificity control), MSLN-CAR, or MSLN-SPARC were transduced with membrane-bound IL-15, with surface expression confirmed by flow cytometry after self-selection with R10 (no IL-2). NK cells were irradiated at 750 cGy immediately before administration. All treatment groups received four i.p. injections of 5 × 10^6^ irradiated NK-92 cells per dose on days 0, 2, 4, and 7, whereas the tumor-only group received vehicle treatment. Body weight, body condition scores (BCS), and clinical signs were monitored twice weekly until predefined study endpoints.

#### Bioluminescence imaging and tumor progression analysis

Tumor burden was monitored longitudinally by bioluminescence imaging (BLI) using the Lago X imaging system (Spectral Instruments Imaging). Mice received D-luciferin (3.75 mg in 250 μL, i.p.) and were imaged 10 min after administration under inhaled isoflurane in the supine position. Images were acquired at indicated time points and analyzed using Aura software (Spectral Instruments Imaging). Regions of interest (ROIs) of consistent area were applied across all mice and time points, and BLI signals were quantified as total flux (photons/s). Tumor burden was calculated as fold change in BLI flux relative to each animal’s pretreatment baseline (day 0). Tumor progression was defined as the first BLI measurement exceeding 3-fold the baseline value, as previously established.^81,82^ Progression-free survival was calculated from day 0 to the first documented progression event, and mice remaining progression-free at their last BLI assessment were right-censored.

#### Endpoint peripheral blood collection

At the experimental endpoint, peripheral blood was collected by cardiac puncture into heparin-containing tubes (Sarstedt). Samples were then processed using red blood cell (RBC) lysis buffer (BioLegend) and stained with LIVE/DEAD Fixable Blue Dead Cell Stain, mCD45-PE, and hCD45-AF700 (BioLegend) for flow cytometry.

### Statistical analysis

Statistical analyses were performed using GraphPad Prism v10.5.0 and JMP Student Edition v18.2.1 (SAS Institute), as applicable. Data are presented as mean ± standard deviation (s.d.). Comparisons among groups were performed using multiple *t*-tests for two groups or one-way or two-way analysis of variance (ANOVA) for multiple groups, followed by the indicated multiple-comparisons tests. Statistical significance was defined as *p* < 0.05. Specific statistical tests performed and corresponding sample sizes (*n*) are indicated in each figure.

## Supplemental Figures and Legends

**Figure S1:**
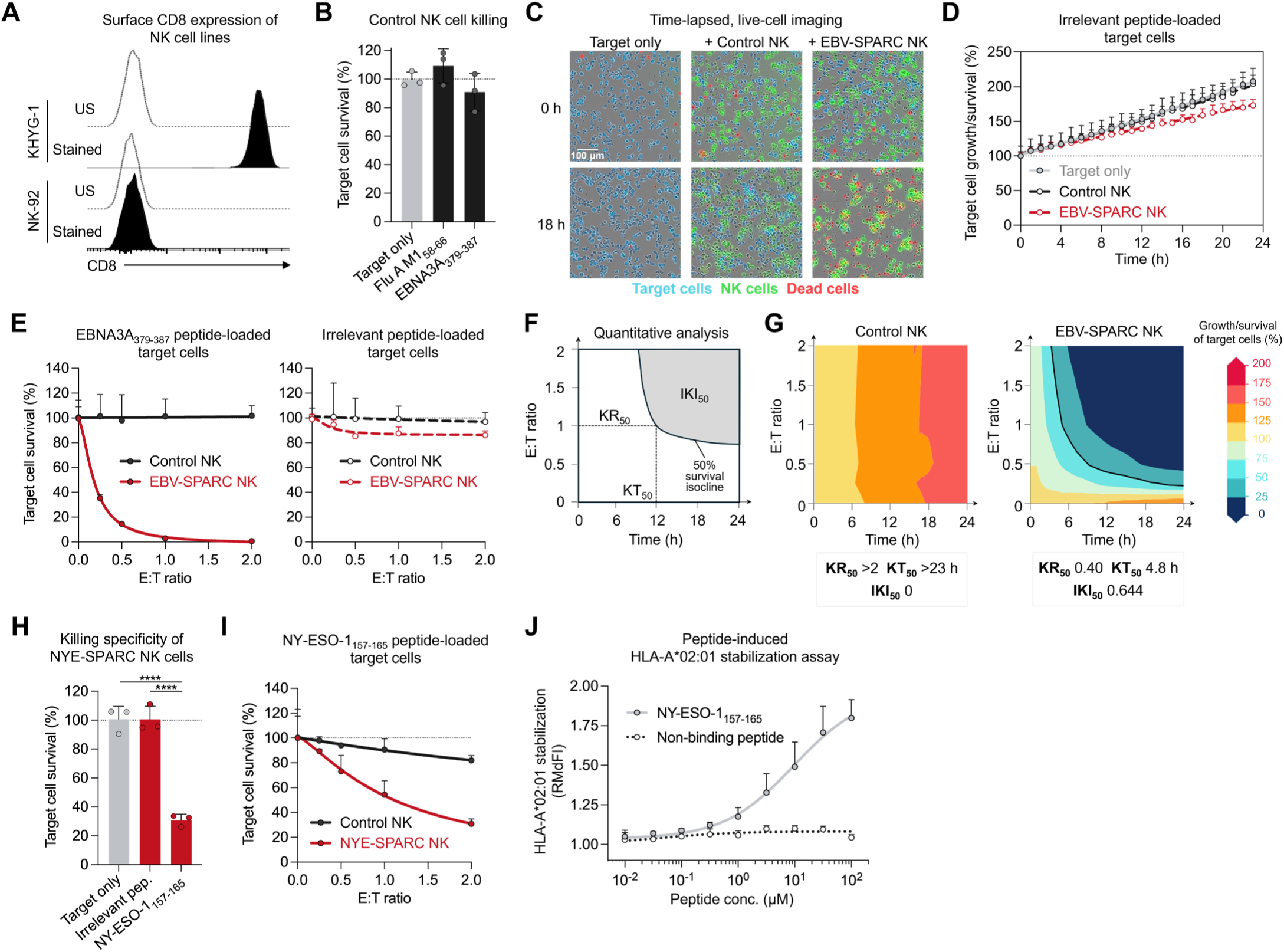
Specificity and functional characterization of pHLA-targeted SPARC NK cells. (**A**) Flow histograms showing surface CD8 expression in wild-type KHYG-1 and NK-92 cells; US, unstained (dotted lines). (**B**) Target cell survival following co-culture of control NK cells with T2 cells loaded with influenza (Flu) A M1_58-66_ peptide or EBNA3A_379-387_ peptide (E:T = 1:1; *t* = 18 h; *n* = 3). (**C**) Representative images from real-time, live-cell imaging of peptide-loaded T2 cells (blue), control or EBV-SPARC KHYG-1 NK cells (green), and dead cells (red) at 0 h and 18 h, acquired using IncuCyte SX5. (**D**) Killing kinetics of control and EBV-SPARC NK cells against irrelevant influenza A M1_58-66_ peptide-loaded T2 cells at E:T = 1:1 (*n* = 3). (**E**) Cytotoxicity of control and EBV-SPARC NK cells against T2 cells loaded with cognate EBNA3A_379-387_ peptide (left) or irrelevant influenza A M1_58-66_ peptide (right) at the indicated E:T ratios at 18 h (*n* = 3). (**F**) Schematic definitions of three cytotoxicity parameters derived from the 50% survival isocline (*C_50_*): KR_50_ (killer-to-target ratio for 50% killing), the lowest E:T ratio at which target cell survival falls to 50% at half of the total assay duration; KT_50_ (killer co-incubation time for 50% killing), the earliest co-culture time at which target cell survival falls to 50% at an E:T = 1:1; and IKI_50_ (integrated killing index), the fraction of the heatmap in which target cell survival is below 50%. (**G**) Cytotoxicity heatmaps showing target cell growth and survival as a function of E:T ratio and co-culture duration for control and EBV-SPARC NK cells against EBNA3A_379-387_ peptide-loaded T2 cells, with the calculated KR_50_, KT_50_, and IKI_50_ values. The 50% survival isocline (*C_50_*) is indicated as a black line where applicable. Heatmaps were generated using mean target-cell growth and survival (*n* = 3) at each condition and time point. (**H**) Target cell survival following co-culture of NYE-SPARC KHYG-1 NK cells with T2 cells loaded with cognate NY-ESO-1_157-165_ peptide or irrelevant MART-1_27-35_ peptide (E:T = 2:1; *t* = 18 h; *n* = 3). (**I**) Cytotoxicity of control and NYE-SPARC NK cells against cognate peptide-loaded T2 cells at indicated E:T ratios at 18 h (*n* = 3). (**J**) Peptide–HLA stabilization assay in T2 cells following overnight incubation with increasing concentrations of NY-ESO-1_157-165_ peptide or an HLA-A*02:01-non-binding peptide (EBNA3A_379-387_, HLA-B*07:02-restricted). Surface HLA-A2 expression was quantified by flow cytometry and expressed as relative median fluorescence intensity (RMdFI), normalized to stained T2 cells without peptide (*n* = 3). Data are presented as mean ± s.d. All cytotoxicity assays were measured by live-cell imaging. KHYG-1 or NK-92 cells expressing a matched fluorescent reporter and an irrelevant transgene were used as controls. Target cell survival (%) was normalized to target-only wells at matched time points; target cell growth and survival (%) over time were calculated as the fraction of live target cells at each time point relative to *t* = 0. Statistical significance in **B** was assessed by one-way ANOVA with Holm-Šídák multiple-comparisons test.

**Figure S2:**
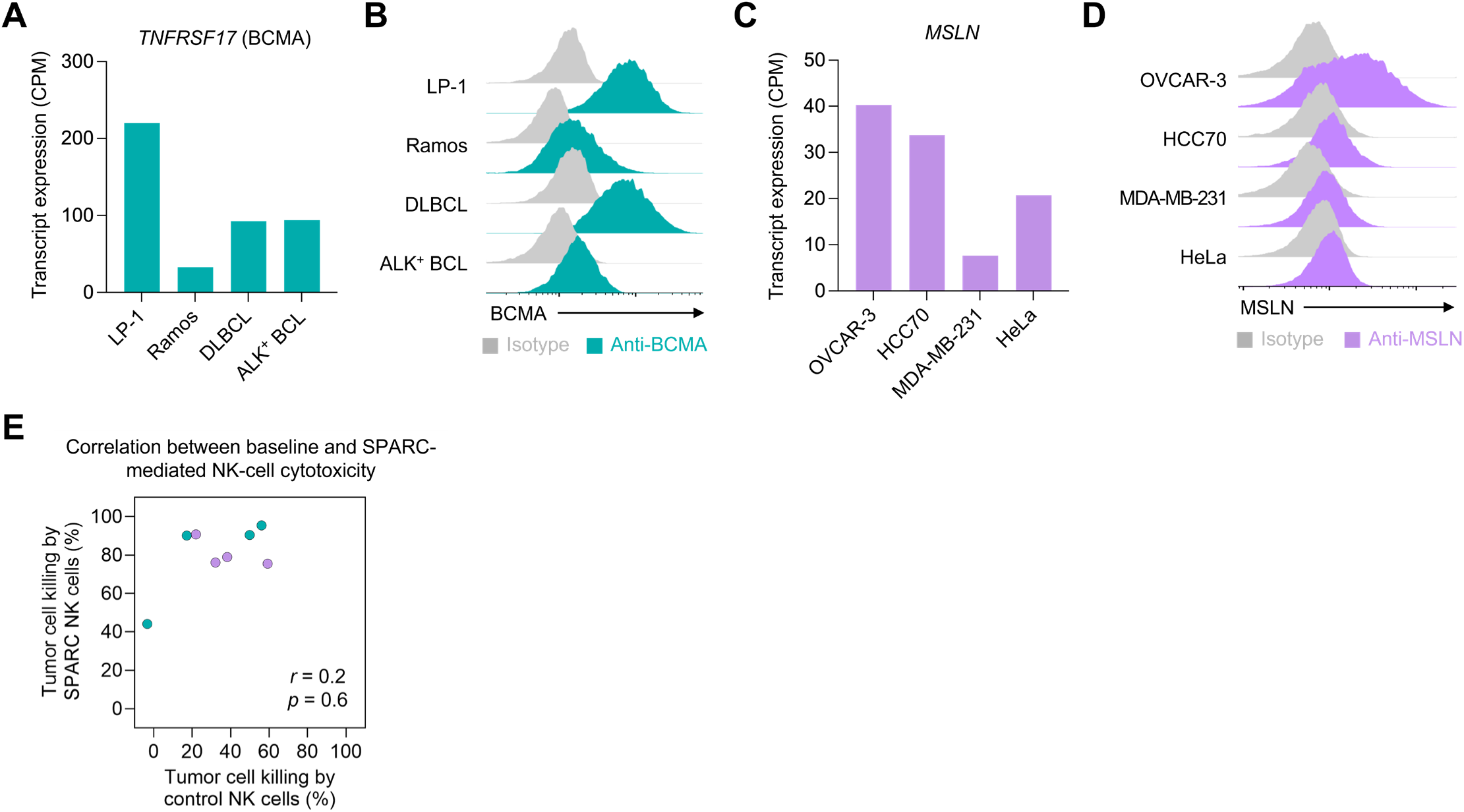
Cell-surface antigen expression and susceptibility to BCMA- and MSLN-SPARC NK-cell cytotoxicity across tumor models. (**A**) *TNFRSF17* (BCMA) mRNA expression in LP-1, Ramos, and primary patient-derived diffuse large B-cell lymphoma (DLBCL) and anaplastic lymphoma kinase-positive B-cell lymphoma (ALK^+^ BCL) cells, quantified from RNA-seq data as counts per million (CPM). (**B**) Representative flow cytometry histograms showing surface BCMA expression in the tumor cells shown in **A**, with matched isotype controls. (**C**) *MSLN* mRNA expression in OVCAR-3, HCC70, MDA-MB-231, and HeLa cells, quantified from RNA-seq data as CPM. (**D**) Representative flow cytometry histograms showing surface MSLN expression in the tumor cells shown in **C**, with matched isotype controls. (**E**) Spearman rank correlation between target cell survival (%) following co-culture with control NK-92 or corresponding SPARC NK-92 cells across BCMA-expressing hematologic tumor cell lines (teal) and MSLN-expressing solid tumor cell lines (purple), using data from Figure 2M. Each point represents the mean target cell survival of an individual tumor cell line (BCMA, *n* = 6; MSLN, *n* = 3–6). Spearman’s correlation coefficient (*r*) and *p-*value are indicated.

**Figure S3:**
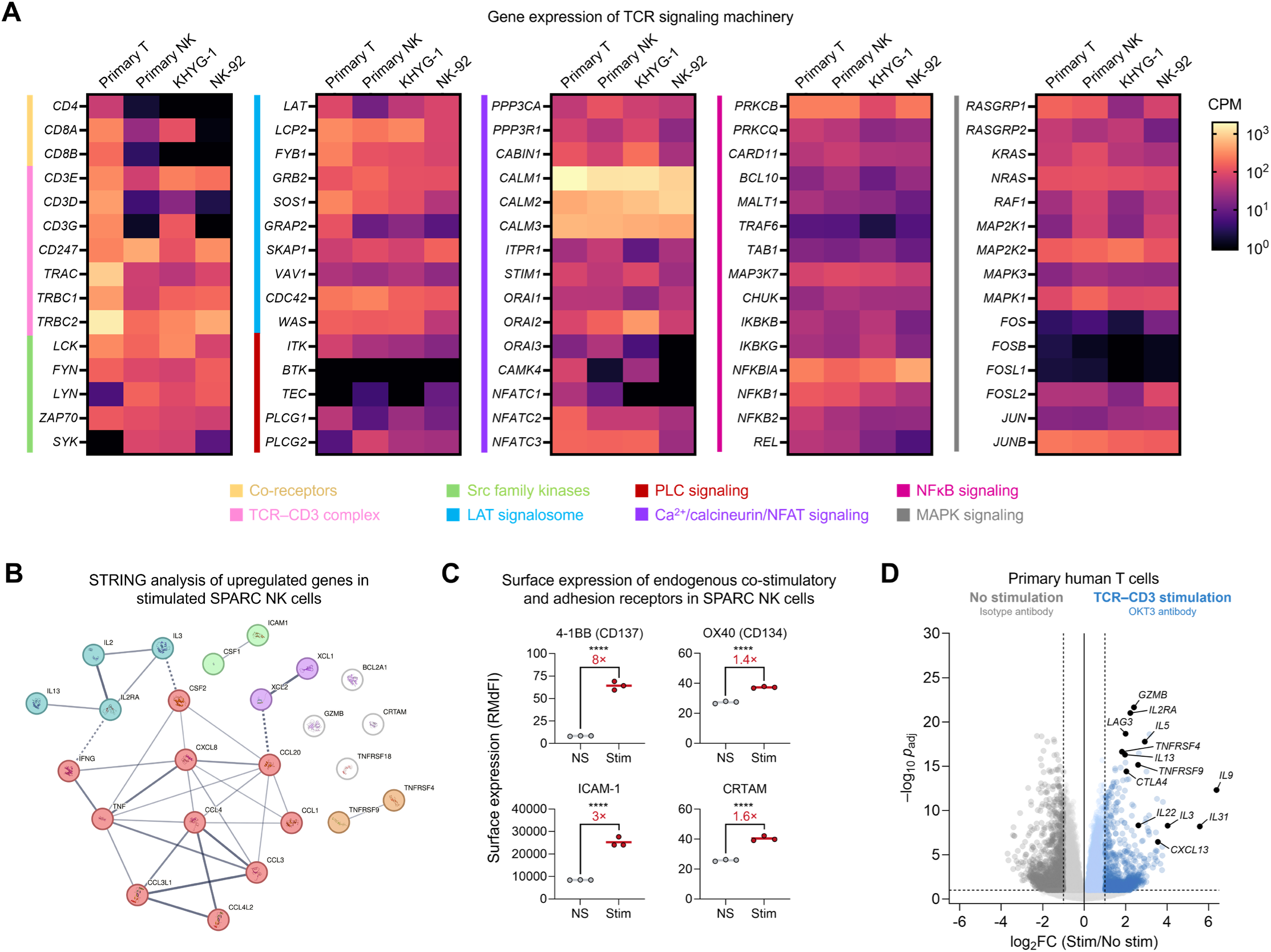
TCR–CD3 signaling components and OKT3-induced transcriptional and phenotypic responses. (**A**) Baseline mRNA expression of genes associated with TCR–CD3 signaling components in peripheral blood-derived primary human T cells, peripheral blood-derived primary human NK cells, wild-type KHYG-1 cells, and wild-type NK-92 cells, quantified by bulk RNA sequencing and expressed as counts per million (CPM). (**B**) Protein association network of 24 DEGs identified and selected following OKT3 stimulation of EBV-SPARC KHYG-1 NK cells relative to isotype-treated controls. Network edges represent STRING functional associations with confidence scores ≥0.500, excluding text-mining evidence. Nodes are colored according to Leiden clustering (resolution parameter = 0.5). The network highlights interconnected cytokine- and chemokine-associated proteins alongside additional activation-associated receptors and adhesion molecules. PPI enrichment *p*-value <10^-16^. (**C**) Relative surface protein expression level (RMdFI) of selected co-stimulatory and adhesion receptors in no stimulation (NS) and OKT3-stimulated (Stim) EBV-SPARC KHYG-1 NK cells, normalized to unstained cells within the same condition (*n* = 3). Numbers represent fold-change between NS and Stim. (**D**) Volcano plot showing differential gene expression in expanded bulk primary human T cells following anti-CD3 (OKT3) stimulation, highlighting key genes significantly upregulated relative to no stimulation (isotype) controls (*n* = 3). Data are presented as mean ± s.d. Statistical significance in **C** was assessed using multiple *t*-tests with correction for multiple comparisons: \*\*\*\**p* < 0.0001.

**Figure S4:**
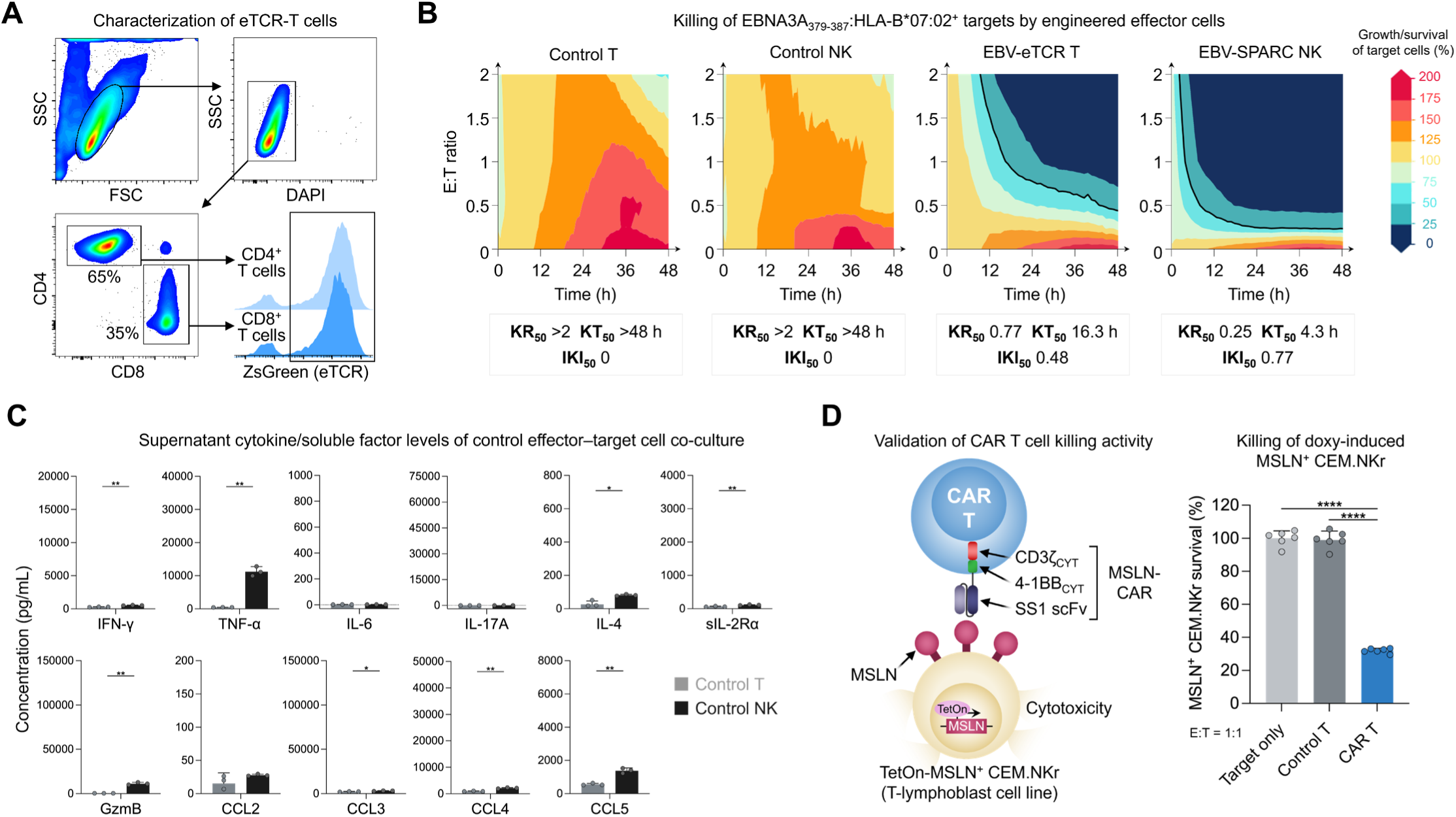
Supporting characterization and functional validation of engineered T- and NK-cell effectors. (**A**) Representative flow cytometry gating strategy for CD4^+^ and CD8^+^ eTCR-T cells. (**B)** Cytotoxicity heatmaps showing target cell growth and survival as a function of E:T ratio and co-culture duration for EBV-eTCR T cells, EBV-SPARC KHYG-1 NK cells, and corresponding control effectors against EBNA3A_379-387_ peptide-loaded T2 cells, with the calculated KR_50_, KT_50_, and IKI_50_ values. The 50% survival isocline (*C_50_*) is indicated as a black line where applicable. Heatmaps were generated using mean target-cell growth and survival (*n* = 3) at each condition and time point. (**C**) Cytokine or soluble factor concentrations (pg/mL) in supernatants collected following 48 h of co-culture between EBNA3A_379-387_ peptide-loaded T2 cells and control T or KHYG-1 NK cells, assessed using a Luminex-based multiplexed ELISA (*n* = 3). Statistical significance was assessed using multiple *t*-tests with correction for multiple comparisons across analytes and conditions: * *p* < 0.05, ** *p* < 0.01. (**D**) Schematic illustration of MSLN-CAR T cells targeting TetOne-MSLN^+^ CEM.NKr with doxycycline-induced surface MSLN expression (left), and survival of MSLN^+^ CEM.NKr cells following 18 h of co-culture with control or MSLN-targeted CAR T cells at E:T = 1:1 (right), measured by flow cytometry (*n* = 6). Target cell survival (%) was normalized to target-only wells. Statistical significance was assessed by one-way ANOVA with Holm-Šídák multiple-comparisons test. \*\*\*\**p* < 0.0001. Data are presented as mean ± s.d. Primary human T cells or KHYG-1 NK cells expressing a matched fluorescent reporter and an irrelevant transgene were used as controls.

**Figure S5:**
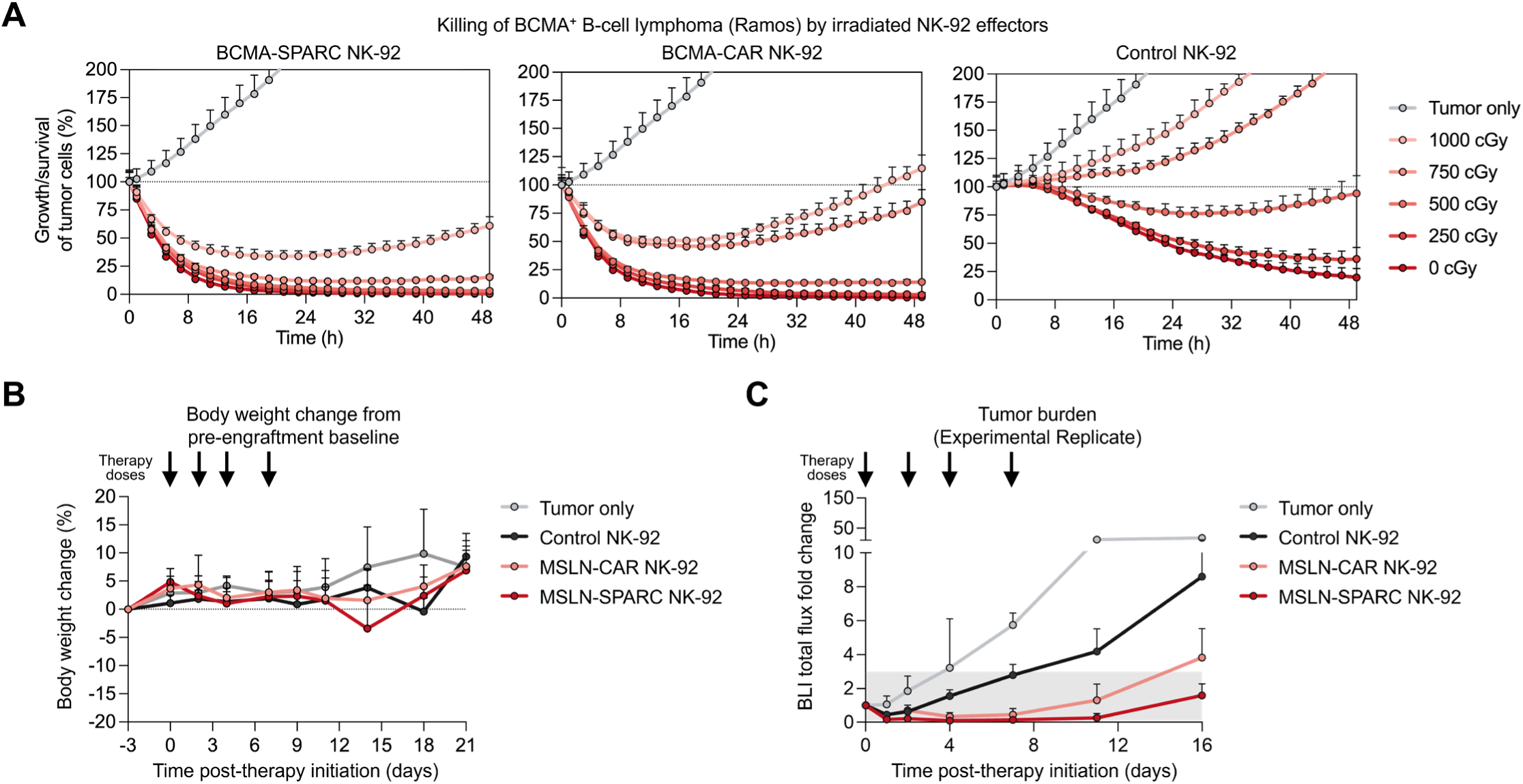
Functional characterization of irradiated NK-92 cells and supporting *in vivo* analyses. (**A**) Killing kinetics of irradiated BCMA-SPARC (left), BCMA-CAR (middle), and control (right) NK-92 cells against Ramos cells at the indicated irradiation doses, measured by live-cell imaging over 50 h (E:T = 1:1; *n* = 3). Tumor cell growth and survival (%) over time were calculated as the fraction of live tumor cells at each time point relative to *t* = 0. Data points exceeding 200% are not displayed. (**B**) Longitudinal body weight changes in mice bearing intraperitoneal HeLa xenografts, calculated as percentage change relative to the pre-engraftment baseline (day –3; *n* = 5 mice per group). (**C**) Longitudinal HeLa tumor burden quantified as BLI total flux fold change relative to baseline (day 0) in a separate experimental replicate (tumor only and MSLN-CAR NK, *n* = 5 mice per group; control NK and MSLN-SPARC NK, *n* = 4 mice per group). The shaded region indicates ≤3-fold increase from baseline, corresponding to the predefined progression threshold. Data are presented as mean ± s.d. NK-92 cells expressing a matched fluorescent reporter and an irrelevant transgene were used as controls in **A**. NK-92 cells expressing BCMA-SPARC, an irrelevant antigen specificity (BCMA), were used as controls in the HeLa (MSLN^low^) mouse model in **C**. All NK-92 cells administered *in vivo* expressed membrane-bound IL-15.

